# Glutaminase localization is coupled to redox balance, nutrient scavenging, and tumor cell invasion through the proto-oncogene VAV1

**DOI:** 10.64898/2026.12.14.773950

**Authors:** Mustafa Emre Gedik, Ella Rose D. Chianis, Katherine M. Johnson, Jing Chen, Omar L. Gutierrez Ruiz, Alex Bittner, Adam M. Zahm, Emily L. Rogers, Ya Li, Janine Rupp, Shixia Huang, Davide Povero, Mimi C. Sammarco, Taro Hitosugi, Mark A. McNiven, Gina L. Razidlo

## Abstract

Oncogenic signaling and metabolic compartmentalization shape nutrient acquisition in cancer, but how these processes are mechanistically coupled remains poorly understood. Here, we identify a noncanonical function of the proto-oncogene VAV1 linking mitochondrial glutamine metabolism to redox control and macropinocytosis in pancreatic ductal adenocarcinoma (PDAC) cells. Although VAV1 potently activates RAC1, ectopic VAV1 expression suppressed macropinocytosis, a RAC1-dependent nutrient-scavenging process. Mechanistically, VAV1 associated with the Kidney-type glutaminase (KGA) isoform of glutaminase 1 (GLS1 KGA) and promoted its mitochondrial localization, and this was independent of VAV1 guanine nucleotide exchange factor (GEF) activity. Depletion of VAV1, or disrupting the VAV1-GLS1 KGA association, impaired GLS1 KGA mitochondrial localization and altered glutamate utilization, reducing glutathione synthesis, thereby increasing cellular and mitochondrial reactive oxygen species and sensitizing cells to phospholipid peroxidation. Restoring redox balance suppressed the increase in macropinocytosis caused by VAV1 loss, establishing redox dysregulation as the link between altered glutamate metabolism and nutrient scavenging. Together, these findings identify a GEF-independent, association-dependent and spatially-resolved function of VAV1 in mitochondrial glutamine metabolism. This study reveals how oncogenic signaling can control glutamate fate, redox balance, and nutrient scavenging through regulation of cellular enzyme localization.

**Graphical Abstract:** 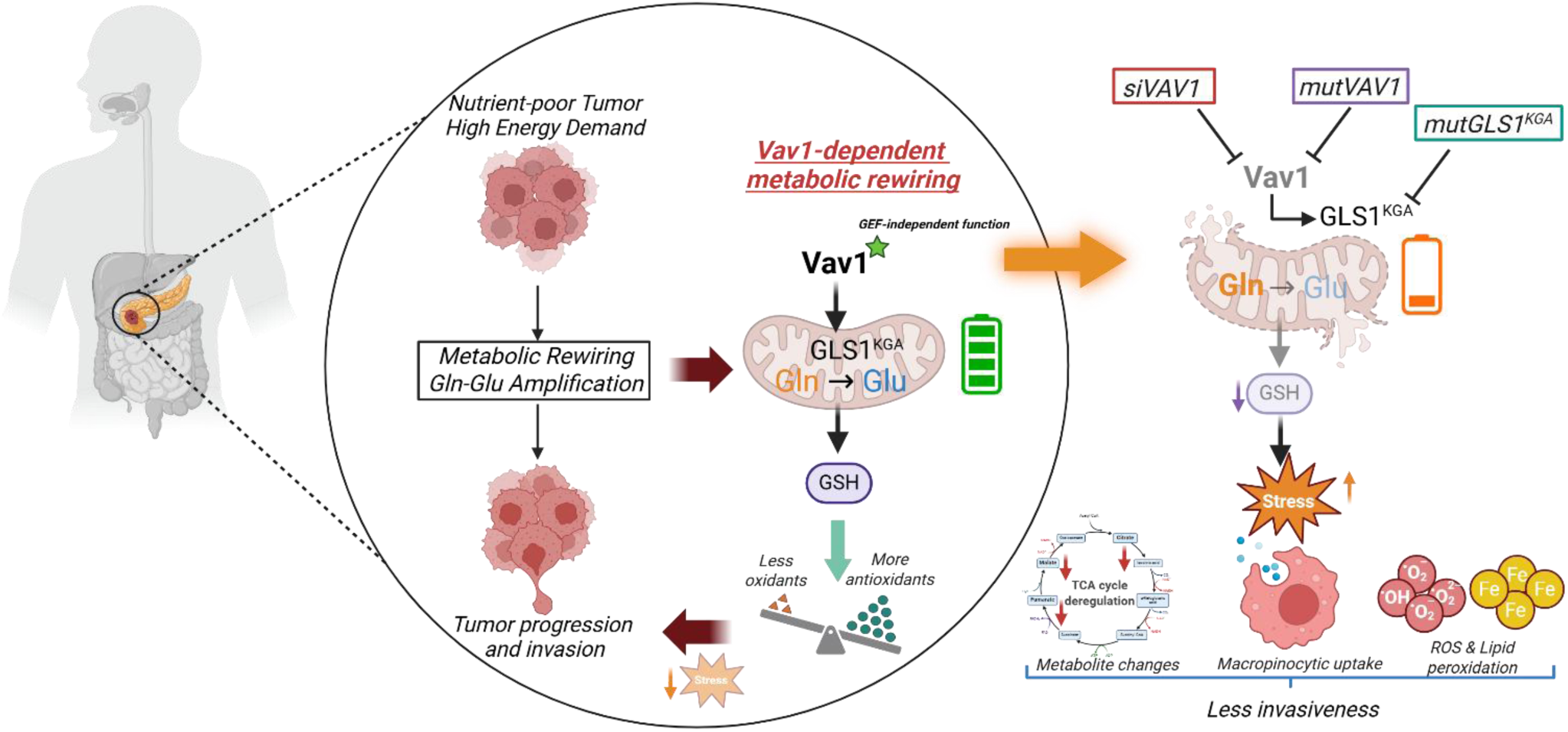

## INTRODUCTION

Pancreatic ductal adenocarcinoma (PDAC) is an aggressive malignancy characterized by tumors that are desmoplastic, hypoxic, and nutrient-poor. This leads to cancer cell metabolic rewiring to survive in nutrient-deprived conditions, fueling tumor growth and invasion under stress conditions that would restrain normal cells ^1–10^.There is an urgent need to understand these metabolic adaptations in PDAC as they hold promise for novel therapeutic interventions targeting the tumor’s fuel supply.

Glutamine is an essential nutrient and metabolic dependency for proliferative pancreatic cancer cells^7,11–13^. Glutamine is converted to glutamate by the mitochondrial enzyme glutaminase 1 (GLS1), a potent target under consideration for cancer therapy^14–16^. While GLS1 inhibitors had limited success as single agents in preclinical models, increasing data suggests inhibition of glutamine metabolism may synergize with additional therapies^7,12,17–22^. When PDAC cells are deprived of glutamine, they can upregulate the RAC1-dependent process of macropinocytosis. This endocytic pathway supports the internalization of extracellular macromolecules such as albumin and extracellular matrix components, allowing the tumor cells to scavenge them as a glutamine source^13,23–25^. This shapes glutamine metabolism as an active area of research toward blocking tumor progression.

GLS1 is a crucial enzyme that initiates glutaminolysis by producing glutamate in mitochondria. GLS1 has two isoforms, Kidney-type glutaminase (KGA) and Glutaminase C (GAC), generated by alternative splicing^26^. Although they share the same catalytic domain, they differ in their C-terminal regions which play a key role in regulating GLS1 function. Previous studies demonstrated the importance of GLS1 GAC in oncogenic transformation and metabolic rewiring^27–29^, though the role of the GLS1 KGA form was less pronounced. Though both isoforms have mitochondrial targeting sequences and show primarily mitochondrial enzymatic activity, the distribution of the GLS1 KGA isoform is somewhat unclear, with both cytosolic and mitochondrial distributions predicted^26^. Given the potent role of glutamine in pancreatic cancer yet the limited therapeutic success of GLS1, understanding the distribution of GLS1, the impact on its activity, and the fate of the resulting glutamate is essential for advancing effective therapeutic strategies.

Glutaminolysis-derived glutamate is a significant source of α-ketoglutarate (α-KG), a key intermediate in the TCA cycle to support ATP production. Glutamate is also used in biomass production via amino acid, nucleotide, and lipid biosynthesis. Additionally, glutamate is a precursor for glutathione (GSH) production, the major intracellular antioxidant that protects cells from oxidative stress, aiding in maintaining cellular redox status. These roles make glutamate a key metabolic hub linking glutaminolysis to energy generation, biosynthesis, and antioxidant defense in rapidly proliferating tumor cells.

The proto-oncogene VAV1 is a guanine nucleotide exchange factor and activator of the potent RAC/Cdc42 signaling cascades that regulate actin dynamics^30,31^. While normally restricted to hematopoietic cells where it is essential for immune activation, VAV1 is ectopically expressed in half of pancreatic cancers, and its aberrant expression in tumor cells correlates with a poor prognosis^32,33^. We and others have established previously that ectopic expression of VAV1 in PDAC promotes tumor growth and metastatic invasion and have identified it as a potential therapeutic target^32,34–38^. In addition to its prominent function as a guanine nucleotide exchange factor (GEF) for RAC and Cdc42, VAV1 has additional GEF-independent functions, although these functions are much less clear, particularly outside of immune cells^30,39^ .

Here we establish a new tumor-promoting role for VAV1 in the regulation of glutaminolysis via a novel subcellular regulation of mitochondrial glutamine metabolism through GLS1 KGA. This is independent of VAV1’s role as a GEF, and instead requires its adapter domains and the ankyrin repeat domain of GLS1 KGA. Perturbing this regulation results in altered production of glutathione and a shift in cellular redox balance, which impacts both macropinocytosis and cell invasion. Therefore, this study establishes how oncogenic signaling integrates metastatic invasion with glutamine metabolism and establishes VAV1 as a critical regulator of metabolic reprogramming in PDAC, providing a potential therapeutic strategy for PDAC patients with high VAV1 expression.

## RESULTS

### VAV1 regulates macropinocytosis-mediated nutrient uptake in PDAC cells by modulating glutamine metabolism

RAC1-mediated macropinocytosis is a major nutrient scavenging pathway to support pancreatic tumor growth^11,40–42^. Because the RAC1 GEF VAV1 supports pancreatic tumor progression^32,35,36,38^, we predicted that ectopic VAV1 expression in PDAC cells would also support macropinocytosis. To test this, we employed a panel of VAV1-positive or negative PDAC cell lines, and knocked down or overexpressed VAV1, respectively, and incubated with the macropinocytic cargo 70,000 MW TMR-dextran. Unexpectedly, siRNA-mediated knockdown of VAV1 in human PDAC DAN-G or Panc04.03 cells dramatically increased macropinocytosis (**Figures 1A-C, S1A-C)**. Conversely, overexpression of VAV1 in human PANC-1 cells, which do not express VAV1, significantly reduced macropinocytosis as measured by uptake of TMR-dextran (**Figures 1D-F**). These results were validated with VAV1-negative human Mia PaCa-2 cells and a murine mKPC cell line **(Figures S1D-H)**. This macropinocytosis-suppressive role of VAV1 was unexpected given that VAV1 activates RAC1, which is required for macropinocytosis.

**Figure 1.**
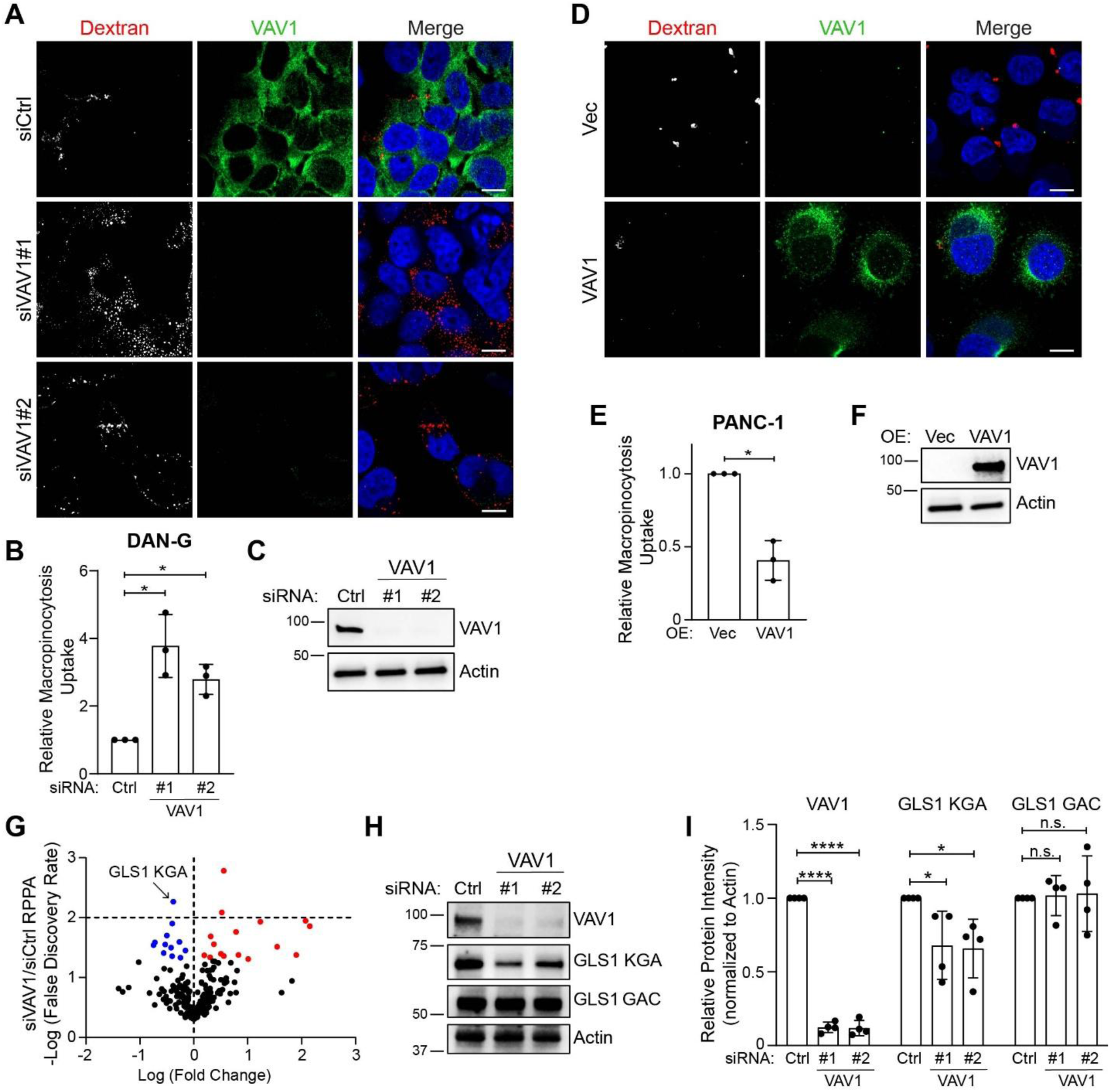
VAV1 suppresses macropinocytosis-mediated nutrient uptake in PDAC cells. **A-C)** VAV1 knockdown (DAN-G cells) significantly increases TMR-dextran uptake, a marker of macropinocytosis (A-B). (C) VAV1 knockdown was validated by western blot. **D-F)** VAV1 overexpression (PANC-1 cells) significantly decreases TMR-dextran uptake (D-E). (F) VAV1 overexpression was validated by western blot. **G-I)** Reverse Phase Protein Array (RPPA) analysis indicates decreased GLS1 KGA in DAN-G following VAV1 knockdown (G). Blue dots represent downregulated proteins and red dots represent upregulated proteins after knockdown of VAV1. The decrease in GLS1 KGA, but not GLS1 GAC, was validated by western blot (H) and relative protein intensities were quantified for VAV1, GLS1 KGA, and GLS1 GAC (I). Scale bar, 10 µm. Bar graphs represent the mean ± SD for at least three independent biological replicates, with individual experiments shown as data points. p values were calculated from raw data using a paired Student’s t test (E) or repeated measure one-way ANOVA with post-hoc Dunnet’s test (B, I). *p < 0.05, ****p < 0.0001, n.s. = not statistically significant.

This result prompted us to investigate additional pathways affected by VAV1. To this end, we performed a Reverse Phase Protein Array (RPPA) in DAN-G cells depleted of VAV1 by siRNA. Intriguingly, VAV1 knockdown led to a modest but significant decrease in protein levels of GLS1 KGA (**Figure 1G**). This finding was confirmed in DAN-G and Panc 04.03 cells, where depleting VAV1 decreased the protein and mRNA levels of GLS1 KGA, but not the GAC isoform of Glutaminase 1 (GLS1 GAC) (**Figures 1H-I, S1I-M).**

As glutaminase catalyzes conversion of glutamine to glutamate to maintain energy metabolism and biosynthetic pathways, changes in glutaminase expression might indicate metabolic alterations dependent upon VAV1. We thus interrogated publicly available metabolomics and RNA-sequencing data to investigate links to metabolic reprogramming in VAV1-expressing cancer cells. Because VAV1 is highly expressed in immune cells^33,43,44^, we used the Cancer Cell Line Encyclopedia (CCLE) dataset^45^ to isolate VAV1-dependent effects on epithelial cells and avoid potential interference by infiltrated immune cells from bulk tumors. We classified PDAC cell lines based on VAV1 expression to curate VAV1+ (10 cell lines) and VAV1- (11 cell lines) subsets (**Figures 2A and S2A)**. We then used bulk RNA-seq data from the CCLE dataset to perform gene set enrichment analysis (GSEA)^46,47^ for genes enriched in VAV1+ versus VAV1- cells and observed differentially expressed genes responsible for metabolic regulation, including glutamine and glutamate metabolism **(Figures S2B-C)**. Metabolomic set enrichment analysis (MSEA)^48^ revealed glutamate metabolism and TCA cycle-related metabolites highly correlated with VAV1 expression in PDAC cells (**Figure 2B**). We next interrogated prior metabolomic data for the CCLE cell lines^49^ and, strikingly, found that basal glutamine levels were lower in VAV1+ PDAC cell lines compared to VAV1- cells (**Figure 2C**). This could be consistent with elevated conversion of glutamine to glutamate in VAV1+ cells. To further validate the clinical relevance of this regulation we used the Clinical Proteomic Tumor Analysis Consortium (CPTAC) PDAC^50^ and TCGA PAAD^51^ patient dataset and found that GLS1 and VAV1 mRNA levels are positively correlated in PDAC patient tumors **(Figure S2D-E)**. Finally, to more directly assess VAV1-dependent effects, we overexpressed VAV1 in PANC-1 cells and performed bulk RNA-sequencing. Glutamate metabolism-related gene signatures were significantly enriched upon VAV1 expression (**Figure 2D**). Together, these datasets suggest a link between VAV1 and Gln/Glu balance.

**Figure 2.**
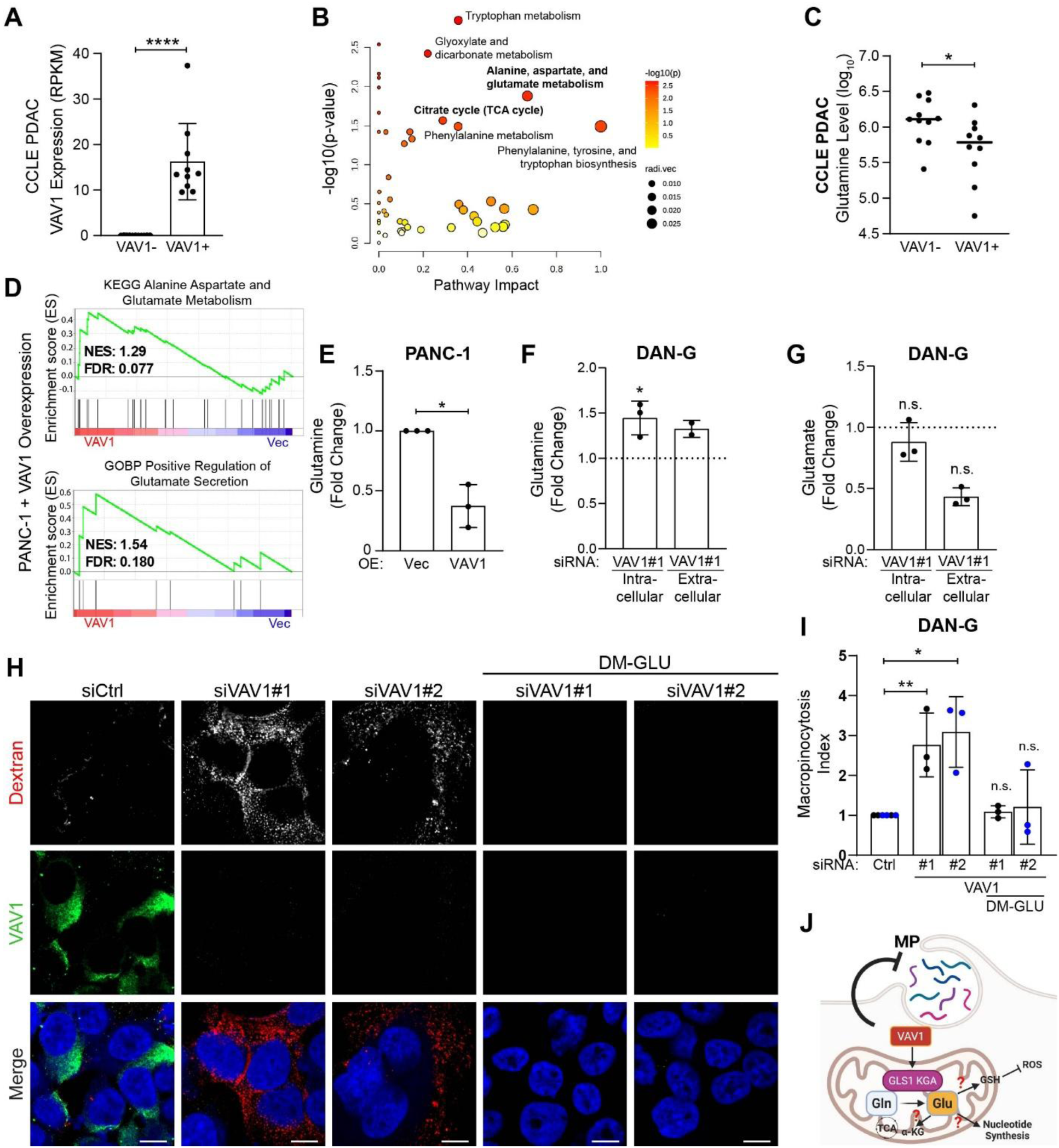
VAV1 inhibits macropinocytosis by modulating glutamine metabolism. **A)** Quantification of VAV1 transcript levels in CCLE PDAC cells designated as VAV1 positive or negative. **B)** Unbiased metabolic set enrichment analysis (MSEA) and pathway enrichment results were performed on transcriptomic data from VAV1+/- CCLE PDAC cells. **C)** Baseline glutamine level between VAV1- and VAV1+ cells from CCLE metabolomic data. **D)** Gene set enrichment analysis (GSEA) was performed on RNA sequencing data from PANC-1 cells overexpressing empty vector vs WT-VAV1. The green curve represents the running Enrichment Score (ES) across the ranked gene list. **E)** Relative intracellular glutamine levels following VAV1 overexpression in PANC-1 cells. **F-G)** Relative intracellular and extracellular glutamine (F) (extracellular glutamine, n=2) and glutamate (G) levels following Vav1 knockdown in DAN-G cells. The dashed line at y=1 indicates normalized levels for siControl. **H-I)** Increased macropinocytosis uptake induced by VAV1 knockdown (DAN-G cells) is rescued by cell permeable Dimethyl L-glutamate (DM-GLU). Representative IF images (H) and quantification (I). **J)** Proposed hypothesis: VAV1 suppresses macropinocytotic uptake by promoting GLS1 KGA conversion of glutamine to glutamate, which has multiple downstream fates. Scale bar, 10 µm. Graphed data represent the mean ± SD for at least three independent biological replicates unless otherwise indicated. p values were calculated using a paired Student’s t test (A, D, E-G) or repeated measure one-way ANOVA with post-hoc Dunnet’s test (2I). *p < 0.05, **p < 0.01, ****p < 0.0001, n.s. = not statistically significant.

To test if altering VAV1 resulted in changes in Gln and Glu concentrations, we measured relative Gln and Glu levels following VAV1 overexpression in PANC-1 cells. Strikingly, VAV1 overexpression depleted intracellular Gln by over 60%, consistent with amplified glutaminolysis (**Figure 2E**). Conversely, we validated these findings by depleting VAV1 in DAN-G cells. VAV1 knockdown led to accumulated glutamine (GLS1 substrate) by nearly 50% (**Figure 2F**) and decreased extracellular (exported) glutamate (GLS1 product) (**Figure 2G**), consistent with either decreased glutaminolysis or altered use of glutamate.

Glutamine-glutamate balance is a prominent regulator of macropinocytosis in pancreatic cancer cells. Glutamine deprivation amplifies macropinocytosis, enabling glutamine scavenging from extracellular cargo; this amplification is rescued by providing exogenous glutamate, indicating it is the glutamate that is critical^25,40^. Since VAV1 knockdown both increased macropinocytosis and led to dysregulation of glutamine/glutamate balance, we hypothesized that the elevated macropinocytosis was induced by Gln/Glu dysregulation, similar to glutamine deprivation, and thus could be rescued by providing exogenous glutamate. Indeed, the elevated macropinocytosis in VAV1 knockdown cells was completely reversed by addition of exogenous cell-permeable dimethyl glutamate (DM-GLU) (**Figures 2H-I, S2F-G)**. Overall, these data demonstrate that VAV1 has a potent and novel role in regulating glutamine metabolism and sensitivity, thereby modulating macropinocytosis (**Figure 2J**).

### VAV1 modulates glutathione production and ROS accumulation

GLS1-derived glutamate may have multiple intracellular fates (**Figure 2J**). To determine the metabolic consequences of VAV1-dependent alteration of Gln/Glu regulation, we first investigated glutamine flux into the TCA cycle. Using ^13^C-glutamine tracing, we measured TCA cycle metabolites in cells depleted of VAV1 and observed that VAV1 knockdown led to a modest but significant reduction in a subset of TCA cycle metabolites derived from ^13^C glutamine (M+4, fumarate, malate, citrate, and aspartate) (**Figures 3A-B and S3A)**. There was a commensurate and moderate increase in incorporation of unlabeled metabolites (M+0), suggesting compensation by different carbon sources such as glucose. There was not a marked reduction in glutamine-derived nucleotide synthesis in the VAV1-depleted cells, as measured by ^15^N-Gln labeling of ATP **(Figure S3B)**. This indicates a slightly disrupted TCA cycle in line with altered glutamine metabolism, and also validated metabolic plasticity of cells to utilize different metabolites to fulfill the same metabolic demands.

**Figure 3.**
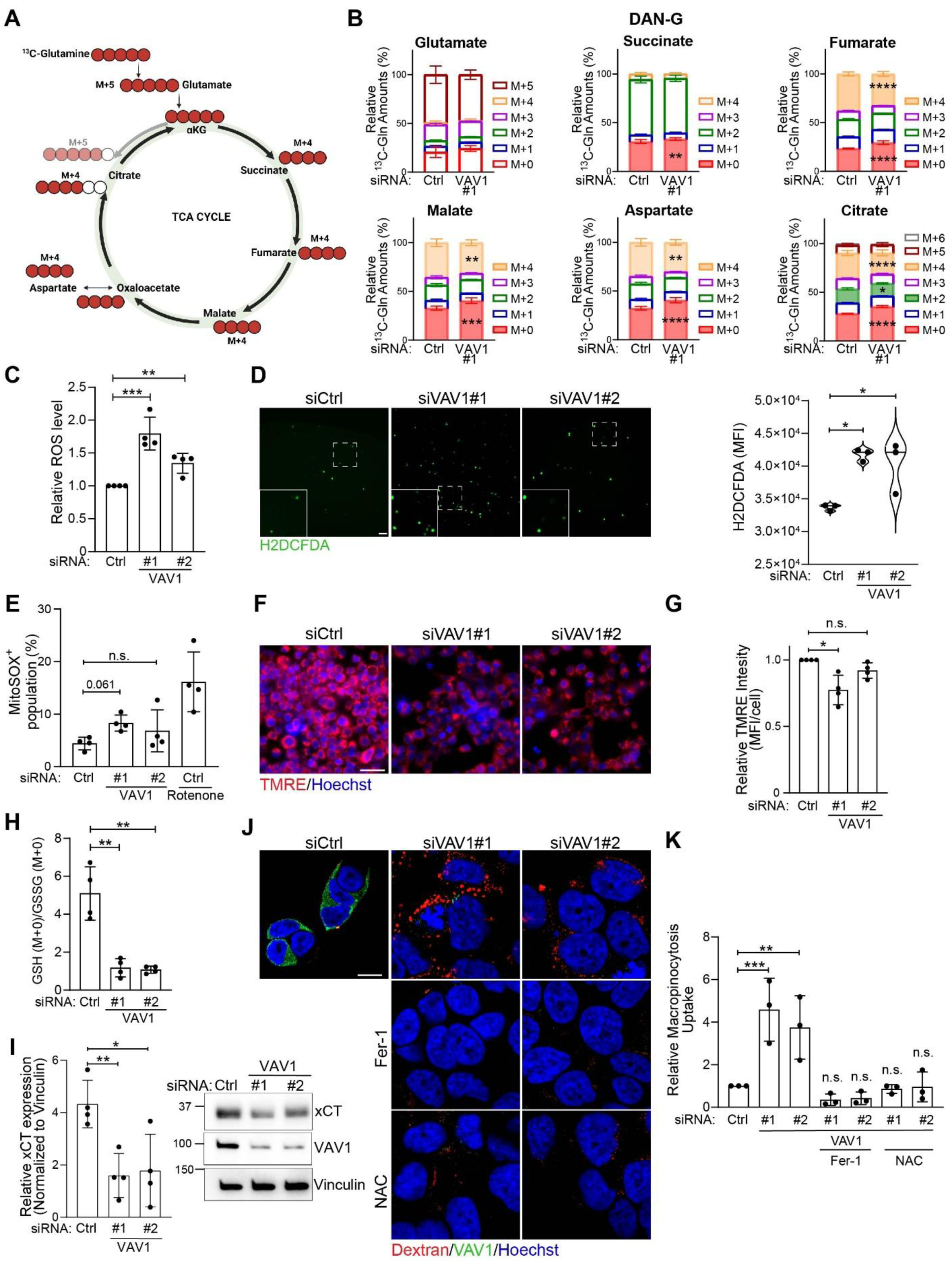
VAV1 modulates mitochondrial respiration and macropinocytosis via redox balance. **A)** Schematic figure of isotope labeled ^13^C glutamine tracing in the TCA cycle. **B)** Metabolic tracing of ^13^C Gln shows decreased Gln-derived (M+4) TCA cycle metabolites in VAV1 knockdown DAN-G cells. **C-E)** VAV1 knockdown increased the levels of intracellular reactive oxygen species (ROS): CellROX (C), H2DCFDA (D), and mitochondrial ROS (MitoSOX) (E) in DAN-G cells. Rotenone was used as a positive control for MitoSOX. **F)** Representative TMRE fluorescence images of DAN-G cells to determine the effect of VAV1 knockdown on mitochondrial membrane potential. **G)** TMRE mean fluorescent intensity (MFI) per cell quantified via measured absorbance (Ex/Em: 549/575) on a fluorescence plate reader in DAN-G cells. **H)** GSH/GSSG ratio decreased in VAV1 knockdown DAN-G cells measured via LC-MS. **I)** Western blot validation and quantification showing knockdown of VAV1 decreased xCT/SLC7A11 protein levels in DAN-G cells. **J-K)** Increased macropinocytosis uptake induced by VAV1 knockdown in DAN-G cells is rescued by the antioxidants Ferrostatin-1 (Fer-1) or N-acetyl cysteine (NAC). Scale bar, 10 µm. Graphed data represent the mean ± SD for at least three independent biological replicates unless otherwise indicated. p values were calculated using a repeated measure one-way ANOVA with post-hoc Dunnet’s test. *p < 0.05, **p < 0.01, ***p < 0.001, n.s. = not statistically significant.

We next assessed whether VAV1 affects mitochondrial oxidative metabolism, Knockdown of VAV1 reduced basal respiration in a Seahorse mitochondrial stress test, though only one of the VAV1 siRNAs indicated significantly lower maximal respiration rates or ATP production compared to VAV1-expressing control cells **(Figure S3C-D)**. Intriguingly, though knockdown of VAV1 decreased mitochondrial respiration somewhat, VAV1 knockdown increased cytosolic reactive oxygen species (ROS), a byproduct of mitochondrial respiration, as measured by two different probes, H2DCDFA and CellROX (**Figure 3C-D**). By both readouts, VAV1 knockdown results in a significant accumulation of intracellular ROS compared to control groups. Mitochondrial ROS accumulation, measured using the MitoSOX-red probe, was modestly increased (**Figure 3E**). The cytosolic ROS accumulation also provided susceptibility to lipid peroxidation^52,53^, which was assessed using the Lipid Peroxidation Sensor BODIPY™ 581/591 C11. Although knockdown of VAV1 independently did not significantly change baseline levels of phospholipid peroxidation, combining VAV1 knockdown with RSL3, a GPX4 inhibitor that disrupts the redox cycle, revealed that VAV1 knockdown cells are more susceptible to phospholipid peroxidation, which was rescued by the antioxidant Ferrostatin-1 (Fer-1) **(Figure S3E)**. This suggests that VAV1-depleted cells are highly sensitive to disruptions in redox balance, priming them for phospholipid peroxidation and oxidative damage.

We predicted that the accumulation of ROS may induce mitochondrial damage. To this end, we used TMRE staining to evaluate whether there is any change in mitochondrial membrane potential induced by VAV1 knockdown. Indeed, VAV1 knockdown cells had decreased TMRE staining intensity, meaning that mitochondria were less polarized compared to control samples (**Figure 3F-G**). This mitochondrial damage was rescued by cell-permeable DM-Glu or the antioxidant N-acetylcysteine (NAC), linking VAV1-dependent glutamate production and ROS regulation to mitochondrial integrity **(Figure S3F)**. These data suggest that VAV1 maintains cellular ROS and redox balance. Consistent with this prediction, gene set enrichment analysis from RNAseq from PANC-1 cells overexpressing VAV1 showed enrichment of pathways reflective of mitochondrial membrane potential and reduced ferroptosis **(Figure S3G-H)**.

The elevation of cytosolic ROS suggested a defect in redox balance in cells depleted of VAV1^54–56^. Glutathione (GSH) is a potent antioxidant central to redox balance in cells, and is generated via assembly of glutamate, cysteine, and glycine^57–59^. Since disruption of VAV1 compromises the glutamine-glutamate balance, we hypothesized that dysregulation of glutaminolysis would also compromise glutathione production. We therefore evaluated GSH levels in VAV1 knockdown cells. Strikingly, GSH was significantly decreased by nearly 50% following VAV1 depletion (**Figures 3H**). To understand the effect of VAV1 depletion on the broader GSH synthesis pathway, we investigated levels of the cystine/glutamate antiporter xCT (gene name *SLC7A11*). Strikingly, xCT levels were markedly reduced when VAV1 was depleted by siRNA in DAN-G cells, consistent with dysregulation of glutamate and GSH levels (**Figure 3I, S3I).**

While glutamine/glutamate balance has been clearly implicated in modulating nutrient scavenging through macropinocytosis in pancreatic cancers^42,60,61^, the mechanisms by which deprivation of glutamate activates macropinocytosis have been somewhat elusive. Given the novel role of VAV1 in regulating glutathione production and ROS levels, we hypothesized that the VAV1-dependent regulation of macropinocytosis might be due to its role in redox balance. Indeed, knockdown of VAV1 elevated macropinocytic uptake of TMR dextran, and this was completely reversed by incubation with the antioxidants NAC or Fer-1 (**Figures 3J-K**). In contrast, VAV1-dependent macropinocytosis was not rescued by cell-permeable α-KG **(Figure S3J-K)**, which was shown previously to restore macropinocytosis presumably driven by defective cellular energetics^25^.

Collectively, these results demonstrate that VAV1 plays a previously unrecognized role in regulating glutamine metabolism and glutamate production, which has multiple downstream fates, including glutathione production, to modulate ROS accumulation and macropinocytic nutrient scavenging.

### VAV1 regulates GLS1 KGA subcellular localization and ultimately affects PDAC invasiveness

Although VAV1 knockdown consistently produced a modest decrease in GLS1 KGA protein levels, it remained unclear whether this effect could explain the metabolic consequences of VAV1 loss, especially given that glutaminase enzymatic activity was unaffected **(Figure S4A)**.

Interestingly, we observed that VAV1 regulated GLS1 KGA subcellular distribution and localization to mitochondria. GLS1 KGA was significantly mislocalized away from mitochondria when VAV1 was depleted by siRNA (**Figure 4A**). Conversely, GLS1 KGA showed a markedly stronger association with mitochondria upon VAV1 overexpression in VAV1-negative PANC-1 or mKPC cells (**Figures 4B and S4B)**. VAV1 did not similarly increase the mitochondrial distribution of GLS1 GAC. On the contrary, overexpression of VAV1 significantly reduced GLS1 GAC localization to mitochondria, indicating specificity for GLS1 KGA and suggesting a potential switch between the isoforms **(Figure S4C)**.

**Figure 4.**
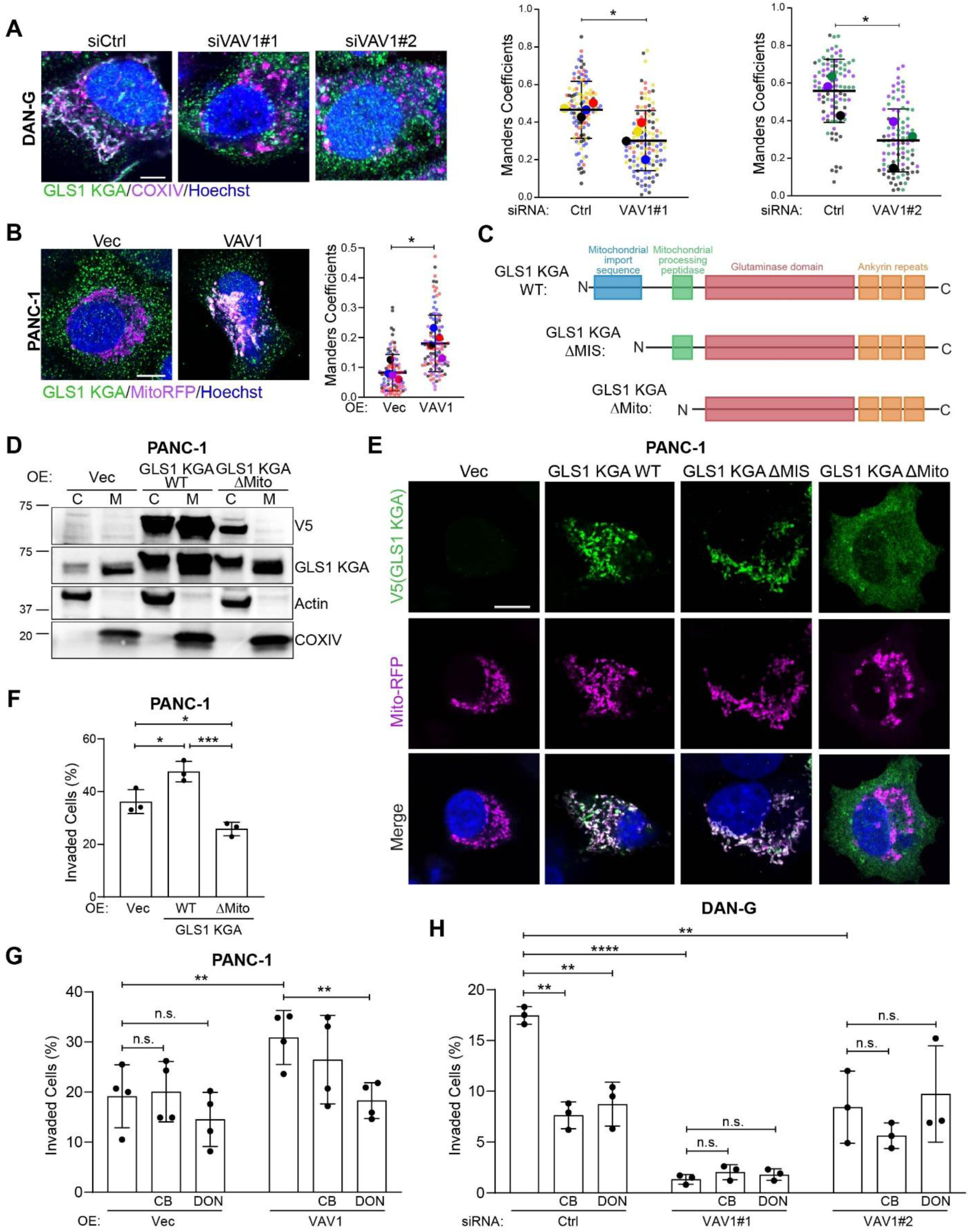
GLS1 KGA localization to mitochondria is regulated by VAV1 and promotes PDAC invasiveness. **A)** Knockdown of VAV1 reduces GLS1 KGA (green) localization to mitochondria (COXIV, magenta) in DAN-G cells. For graphed data points, each color represents an independent biological replicate. Small points indicate individual cells, and larger points are the means of individual biological replicates. **B)** Overexpression of VAV1 increases GLS1 KGA (green) localization to mitochondria (MitoRFP, magenta). FLAG-staining for VAV1 is not shown. **C)** Domain structure of GLS1 KGA demonstrating deletion mutants. ΔMIS lacks the N-terminal 16 amino acids with the canonical mitochondrial targeting sequence, and ΔMito lacks the N-terminal 85 amino acids up to the MPP cleavage site. **D-E)** Mislocalization of GLS1 KGA ΔMito by cell fractionation followed by western blot (D) and immunofluorescence staining (E) in PANC-1 cells. **F)** Overexpression of GLS1 KGA ΔMito inhibits transwell invasion in PANC-1 cells. **G)** Transwell invasion assays demonstrating VAV1-induced sensitivity to DON in PANC-1 cells. Overexpression of VAV1 makes PANC-1 cells more sensitive to the anti-invasive effects of DON. **H)** Transwell invasion assays demonstrating knockdown of VAV1 reduces sensitivity of DAN-G cells to the anti-invasive effects of CB-839 and DON. Scale bars, 10 µm. Graphed data represent the mean ± SD for at least three independent biological replicates unless otherwise indicated. p values were calculated using a paired t-test (A, B), repeated measure one-way ANOVA with post-hoc Dunnet’s test (F), or repeated measure two-way ANOVA followed by a Sidak’s multiple comparison test (G-H). *p < 0.05, **p<0.01, ***p < 0.001 ****p < 0.0001, n.s. = not statistically significant.

While GLS1 GAC has been clearly shown to be mitochondrial^27^, limited predictions and staining data suggested GLS1 KGA distribution is less clear and that it may also have a cytosolic distribution, though the metabolic and functional consequences of retaining GLS1 KGA in the cytosol are not known. To determine if forced mislocalization of GLS1 KGA out of the mitochondria had functional consequences, we generated a mutated form of GLS1 KGA deficient in mitochondrial localization. Deletion of the amino terminal mitochondrial import sequence (MIS)^27,62^ of GLS1 KGA itself was not sufficient to disrupt mitochondrial targeting (**Figure 4C-E**). Therefore, we further deleted up to the cleavage site for the mitochondrial processing peptidase (MPP), which would be removed after import into the mitochondria (GLS1 KGA ΔMito, **Figure 4C**), and confirmed that this larger deletion did result in cytosolic distribution of GLS1 KGA using both immunofluorescence and mitochondrial fractionation (**Figures 4D-E, S4D-E)**.

We next defined the cellular consequences for altered GLS1 KGA localization. Since we and others have shown that VAV1 potently regulates tumor cell invasion, we tested if VAV1-dependent GLS1 KGA localization might also promote invasion. Critically, GLS1 KGA ΔMito significantly reduced invasiveness of PANC-1 and MIA-PaCa-2 cell lines (**Figures 4F and S4F)**. This led us to speculate that VAV1 promotes tumor cell invasion at least in part through modulating GLS1 KGA distribution and glutamine metabolism. We therefore tested the requirement for glutamine metabolism in VAV1-dependent tumor cell invasion by treating cells with the GLS1 inhibitor CB-839 and the glutamine mimetic and antagonist 6-diazo-5-oxo-L-norleucine (DON), which impair glutamine-dependent processes and have been efficacious in preclinical models in targeting pancreatic cancers^12,63,64^. The invasion of VAV1-negative PANC-1 or mKPC cells was largely unaffected by either treatment but was bolstered by VAV1 overexpression. Strikingly, VAV1 overexpressing cells were particularly sensitized to DON treatment, exhibiting a significant decrease in invasion compared to vehicle treatment (**Figures 4G and S4G)**. Conversely, both CB and DON significantly reduced invasion of VAV1-positive DAN-G cells. However, following knockdown of VAV1, which itself reduces invasion, neither treatment had a further effect on tumor cell invasion (**Figure 4H**). These data are consistent with VAV1-dependent invasion requiring glutamine metabolism. Overall, these results demonstrate that VAV1 regulates GLS1 KGA mitochondrial distribution, which affects cellular invasion and potentially could be exploited using dual approaches that disrupt glutamine homeostasis, thereby inhibiting tumor cell invasion.

### VAV1 association with GLS1 KGA regulates its mitochondrial distribution and redox balance

We next investigated the molecular mechanisms by which VAV1 regulates GLS1 KGA mitochondrial localization and which domains of GLS1 KGA are required (**Figure 5A**). We first tested if VAV1 associates with GLS1 KGA using a proximity ligation assay (PLA), which detects interactions within 40nm and thus suggests an association. Indeed, and somewhat surprisingly, VAV1 is in extremely close proximity with GLS1 KGA, yielding a high PLA signal (**Figures 5B-C**). We then tested which GLS1 domain is required for association with VAV1 using overexpression of GLS1 KGA deletion mutants (**Figure 5A**). As VAV1 specifically affected GLS1 KGA and not GLS1 GAC (**Figure 1**), we focused on structural differences between the isoforms. The GLS1 KGA isoform is distinct from GLS1 GAC in its C-terminus, including its ankyrin repeat domains. Indeed, deletion of the ankyrin repeats (ΔAnk) dramatically reduced the association of GLS1 KGA with VAV1, indicating the ankyrin repeat domain is critical for this association. Blocking GLS1 KGA mitochondrial localization (ΔMito) also significantly reduced the PLA signal, indicating the N-terminal domain or mitochondrial targeting is required for GLS1 KGA to associate with VAV1 (**Figures 5B-C**).

**Figure 5.**
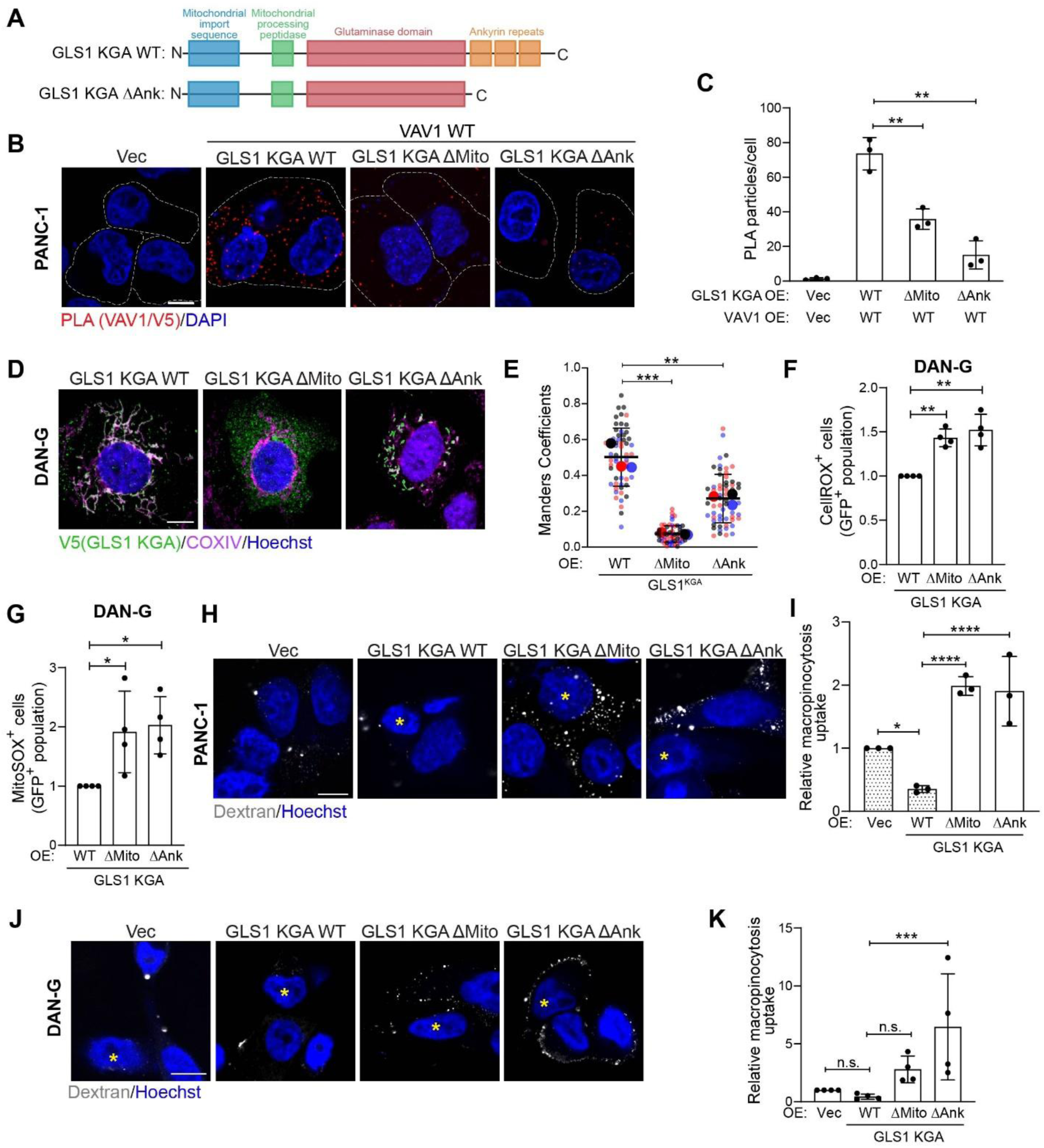
The GLS1 KGA Ankyrin repeat domain regulates mitochondrial localization and macropinocytosis. **A)** Domain structure of GLS1 KGA and the deletion of the Ankyrin repeats domain (ΔAnk). **B-C)** Proximity ligation assay (PLA, red) of WT VAV1 and mutated forms of GLS1 KGA co-transfected into PANC-1 cells. Transfected cells are outlined. The mean number of PLA puncta indicating extremely close proximity was quantified per cell (C). **D-E)** GLS1 KGA ΔMito or ΔAnk (V5 epitope tag, green) mislocalize away from mitochondria (COXIV, magenta) in DAN-G cells. In E, each color represents an independent biological replicate. Small points indicate individual cells, and larger points are the means of individual biological replicates. **F-G)** Cellular (F) and mitochondrial (G) ROS accumulation in DAN-G cells overexpressing GLS1 KGA WT, ΔMito, or ΔAnk (co-expressing EGFP) measured by flow cytometry. **H-K)** TMR-dextran uptake (white) indicating macropinocytosis in PANC-1 (H-I) or DAN-G (J-K) overexpressing the indicated forms of GLS1 KGA. Transfected cells are marked by a yellow star. Shaded bars in (I) represent the same control and WT conditions shown in Fig S5H since the mutants were run in the same experiments, but are split out for clarity of presentation. Graphed data represent the mean ± SD for at least three independent biological replicates unless otherwise indicated. p values were calculated using a repeated measure one-way ANOVA with post-hoc Dunnet’s test. *p < 0.05, **p < 0.01, ***p < 0.001 ****p < 0.0001, n.s. = not statistically significant.

We then tested if disrupting the association with VAV1 affected GLS1 KGA mitochondrial localization or cellular function. Indeed, GLS1 KGA ΔAnk , which has reduced proximity to VAV1, displayed decreased colocalization with mitochondria, similar to VAV1 knockdown (**Figures 5D-E**). The functional consequences of disrupting GLS1 KGA mitochondrial localization or VAV1 association were then interrogated by measuring cellular and mitochondrial ROS. To identify transfected cells, EGFP was co-expressed with GLS1 KGA WT, ΔMito or ΔAnk in DAN-G cells, and total and mitochondrial ROS were measured by flow cytometry in EGFP-positive cells. Critically, both intracellular and mitochondrial ROS were increased in the GLS1 KGA ΔAnk mutant-expressing cells, indicating redox imbalance upon disrupting the association with VAV1 and mitochondrial localization of GLS1 KGA (**Figures 5F-G**). Strikingly, deletion of the ankyrin repeats or disrupting the localization of GLS1 KGA also profoundly dysregulated macropinocytosis. Overexpression of wild type GLS1 KGA suppressed macropinocytosis, similar to overexpression of VAV1. However, this suppression was completely blocked by disrupting its mitochondrial targeting or deleting the ankyrin repeats (**Figures 5H-K**). The expression of the GLS1 KGA constructs was validated by immunofluorescence. These data suggest that VAV1 association regulates GLS1 KGA mitochondrial distribution and subsequently maintains redox balance.

The regulation of mitochondrial localization of GLS1 KGA is not well understood beyond the presence of its N-terminal mitochondrial targeting sequence, though this does not seem to be sufficient to explain differences in localization between isoforms that share the same N-terminus. We hypothesized that posttranslational modification of GLS1 KGA might modulate its distribution, and that this might be regulated by VAV1-dependent signaling. Therefore posttranslational modifications of GLS1 KGA were assessed via immunoprecipitation of endogenous GLS1 KGA followed by mass spectrometry, comparing both VAV1-positive DAN-G cells versus VAV1-negative PANC-1 cells and DAN-G cells with or without VAV1 knockdown. We consistently observed that the GLS1 Ankyrin repeat domain, which is specific for GLS1 KGA but excluded from the GLS1 GAC isoform, was phosphorylated on multiple residues in a VAV1-dependent manner, with the specific residues varying by experiment (Ser575, Thr588, Thr622) **(Figure S5A-B)**. We also observed VAV1-dependent phosphorylation of Y370 in the glutaminase domain. To test if these phosphorylation sites were responsible for the association with VAV1, we mutated each of the identified phosphorylation sites and then co-transfected the GLS KGA mutants with VAV1 WT into PANC-1 cells and performed a PLA assay. Due to the experimental variation in the phospho-sites identified in the ankyrin repeat domains, we hypothesized that these sites might be compensatory or similarly regulated, and thus generated a triple mutant (3pMut; S575A, T588A, T622A). Notably, combined mutation of the phosphorylation sites in the ankyrin repeat domains, but not Y370F, reduced the PLA signal, suggesting a disrupted association **(Figure S5C-D)**, reduced GLS KGA mitochondrial localization **(Figures S5E-F)**, and amplified macropinocytosis **(Figure S5G-J)**. Thus, we report novel phosphorylation sites of GLS1 KGA that may regulate or be regulated by association with VAV1, and also regulate GLS1 mitochondrial distribution and macropinocytosis.

### VAV1 promotes GLS1 KGA localization in a GEF-independent manner

Rho GTPases have previously been implicated in GLS1 mitochondrial activity, though the mechanisms are not clearly defined^28^. As VAV1 is a potent guanine exchange factor (GEF) and activator of Rho GTPases including RAC and Cdc42, we tested if VAV1’s GEF activity was required for association with GLS1 KGA or regulation of Gln metabolism using an inactivating point mutation in the Dbl homology domain^35,43,65,66^ (L278Q, GEFmut) (**Figure 6A**). Mutated forms of VAV1 were expressed in PANC-1 cells, which do not express endogenous VAV1. Intriguingly, VAV1 association with GLS1 KGA was independent of VAV1’s GEF function, based on proximity ligation assay, as the GEF-deficient mutant interacted with GLS1 KGA to the same extent as VAV1 WT (**Figure 6B-C**). To determine which of VAV1’s GEF-independent functional domains regulate GLS1 KGA, additional point mutations and deletion constructs were expressed in PANC-1 cells. Notably, deletion of the N-terminal calponin homology domain (ΔCH) or point mutation of the SH2 domain (R696A), but not the C-terminal SH3 domain, disrupted the association with GLS1 KGA (**Figure 6B-C**). These results suggest VAV1 regulates GLS1 KGA by a signaling or scaffolding mechanism, rather than via its canonical GEF activity.

**Figure 6.**
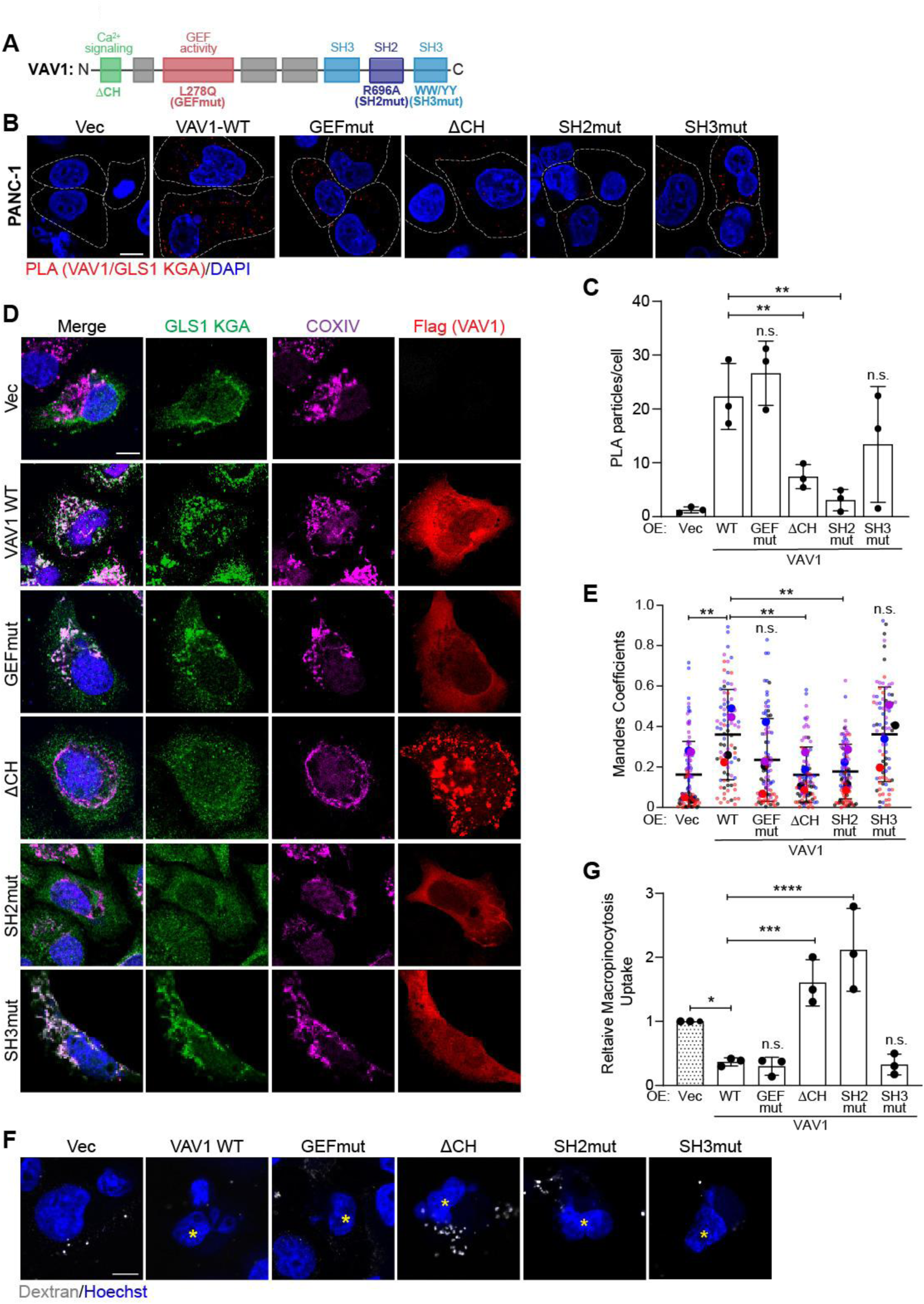
VAV1 regulates GLS1 KGA mitochondrial localization and macropinocytosis in a GEF-independent manner. **A)** Domain structure of VAV1. Functions of domains are noted above and disruptive mutations are noted below. **B-C)** Proximity ligation assay (PLA, red) of different mutated forms of VAV1 overexpressed in PANC-1 cells. Transfected cells are outlined. The mean number of PLA puncta indicating extremely close proximity was quantified per cell (C). **D-E)** GLS1 KGA (green, endogenous) localization to mitochondria (COXIV, magenta) in PANC-1 cells overexpressing the indicated forms of VAV1 via immunofluorescence. In E, each color represents an independent biological replicate. Small points indicate individual cells, and larger points are the means of individual biological replicates. **F-G)** TMR-dextran indicating macropinocytosis in PANC-1 cells overexpressing different mutated forms of VAV1. Transfected cells are marked by a yellow star. The mean number of TMR puncta was quantified per cell (G). Shaded bars in (G) represent the same control conditions shown in Fig 5I and S5H since the mutants were run in the same experiments, but are split out for clarity of presentation. Graphed data represent the mean ± SD for at least three independent biological replicates unless otherwise indicated. p values were calculated using a repeated measure one-way ANOVA with post-hoc Dunnet’s test. *p < 0.05, **p < 0.01, ***p < 0.001 ****p < 0.0001, n.s. = not statistically significant.

To assess whether the association between VAV1 and GLS1 KGA regulates GLS1 KGA mitochondrial localization, the mutated VAV1 constructs were transfected into PANC-1 cells and the distribution of endogenous GLS1 KGA was measured by immunofluorescence via colocalization with mitochondria. Again, VAV1-dependent mitochondrial localization of GLS1 KGA was independent of VAV1 GEF function, as mutation of the GEF domain did not significantly affect mitochondrial localization of GLS1 KGA (**Figures 6D-E**). Instead, the deletion of the N-terminal calponin homology domain (ΔCH) and mutation of SH2 (R696A) domain, which disrupt Vav1-GLS1 KGA association, markedly disrupted the mitochondrial distribution of GLS1 (**Figures 6D-E**). Similar results were observed using biochemical mitochondrial fractionation where mutation of the VAV1 ΔCH or SH2 domain reduced GLS1 KGA in the mitochondrial fraction **(Figure S6A-B)**.

Finally, the functional and metabolic consequence for the VAV1-GLS1 KGA axis was tested by defining the effects of the VAV1 mutants on macropinocytic uptake. Consistent with the findings above, cells overexpression of VAV1 suppressed macropinocytosis, marked by reduced uptake of TMR-Dextran. Notably, this was not reversed by mutations disrupting the GEF activity, indicating again that this is a GEF-independent effect (**Figure 6F-G**). In marked contrast, the effects on macropinocytosis were completely blocked by VAV1ΔCH or the VAV1 SH2 mutant, which impair association with GLS1 KGA and which disrupt GLS1 KGA mitochondrial localization. Overall, these data show that VAV1 regulates glutamine metabolism leading to aberrant macropinocytic scavenging in a GEF-independent manner.

## DISCUSSION

A promising avenue for cancer therapy is interfering with the unique metabolic dependencies of cancer cells to restrict tumor progression. Interference with these pathways, including a dependence on glutamine induced by oncogenic KRAS mutations, could be exploited for therapeutic value and would spare toxicities to normal cells given their tumor-specific activity. In this study, we have uncovered a novel role for the proto-oncogene VAV1 in regulating glutamine metabolism, with subsequent consequences for macropinocytosis, redox balance, and tumor cell invasion, and potentially identified glutamine dependence as a therapeutic vulnerability for VAV1-positive PDAC tumors. Critically, this study also uncovered a spatial regulation of glutamine metabolism and redox balance based on the subcellular localization of glutaminase1 KGA isoform (GLS1 KGA). The findings presented here indicate that the subcellular distribution of GLS1 KGA is essential for the specificity of its canonical function, particularly governing redox balance via production of glutamate. While the GAC isoform has been most clearly implicated in cancer thus far, our results suggest GLS1 KGA mitochondrial localization mediates a VAV1-dependent spare capacity for glutathione production.

PDAC cells compensate under nutrient- and oxygen-limited conditions by activating macropinocytosis, a stress-adaptive process that facilitates the uptake of extracellular fluids and macromolecules^40,42,61^. As Rho-family GTPases such as RAC and Cdc42 are required for macropinocytic activity^60,67^, it was surprising that knockdown of VAV1 upregulates macropinocytosis (Figure 1), regardless of the consequential reduction in RAC activity overall in PDAC cells^34,35^. We speculate that the pool of RAC1 activated by VAV1 may be distinct from the pool of RAC1 locally activating the membrane-cytoskeletal dynamics required for macropinocytosis, and that one of numerous additional GEFs may instead drive macropinocytosis-associated RAC1 activity. Indeed, there are over 25-30 known RAC1 GEFs^68^. Cancer cell lines likely express distinct combinations of these GEFs^35^, though their specific contributions and spatiotemporal regulation are not known, particularly in pancreatic cancer cells. It was also surprising that VAV1, a factor associated with a worse outcome and increased PDAC growth and invasion^32,34^, would restrain macropinocytosis. This is likely a consequence of its metabolic regulation, rather than a direct inhibition, and potentially represents a decreased need for extracellular scavenging upon VAV1 expression.

Recent studies show that macropinocytosis is highly regulated by different metabolites and cell polarity proteins^23,69,70^. This leads tumor cells not only to survive in stress conditions but also induces a damage response and promotes therapeutic resistance^71^. Glutamine deprivation, in particular, has been shown to upregulate macropinocytosis through EGFR and PAK signaling and through TCA cycle regulation^25^. In addition to its role in mitochondrial energetics, glutamate is a building block of glutathione, which is a critical antioxidant in cells and maintains redox balance ^26,72^. Here we have uncovered that macropinocytosis induced by VAV1/glutamate dysregulation is due to increased reactive oxygen species, as extracellular antioxidants suppress macropinocytosis in VAV1-depleted cells (Figure 3). This implicates oxidative stress in the stress-responsive upregulation of macropinocytosis, which may be comparable to ROS-dependent upregulation of phagocytosis in immune cells or NRF2-dependent macropinocytosis following oxidative stress^73–75^. We speculate that oxidation of specific signaling proteins might activate pro-macropinocytic signaling, as reactive oxygen species can oxidize Cys residues and serve as potent, and very transient, signaling modifications. We also observed a striking decrease in xCT expression following depletion of VAV1. It is not yet clear if this is upstream or downstream of the effects on GLS1 KGA. Future work will identify mechanisms by which ROS signals upregulate macropinocytosis in tumor cells.

While the two distinct isoforms of GLS1 share catalytic function in hydrolysis of glutamine^26,76,77^, the GAC isoform has most clearly been implicated in cancer to this point, showing stronger catalytic activity and correlation with worse overall survival, and thus has implications for clinical targeting^27,78–81^. As such, the KGA isoform has been less studied in cancer cells, and it is still unclear how specific glutaminase isoforms are regulated differently across various tissues and if the forms have redundant or unique metabolic functions^26,82^. Both isoforms have an intact mitochondrial import sequence (MIS), mitochondrial processing peptidase (MPP) and glutaminase domains, but only GLS1 KGA contains unique ankyrin repeat domains (ANK) near the C-terminus. There is limited knowledge about the function of the ANK domain in GLS1 though it appears to regulate protein stability and mediates protein–protein interactions^83–85^. Here we identify that the ANK domain is required for GLS1 KGA association with VAV1 (Figure 5) and thus may function in the same complex. While overall glutaminolysis was not affected by knockdown of VAV1, shifting the mitochondrial balance of GLS1 KGA dictated the production of glutamate designated for glutathione. As VAV1 overexpression also and conversely reduced GLS1 GAC mitochondrial localization, these data implicate spatial regulation of the glutaminase isoforms in directing the fate of glutaminolysis-derived glutamate. Disrupting GLS1 KGA localization through deletion of its mitochondrial targeting domain, manipulating VAV1 expression, or mutation of its ANK repeats, all resulted in increased ROS, commensurate with decreased GSH. This could be because the localization of the resulting glutamate dictates the pathway of its utilization, or could be related to the action of transporters for glutamine, glutamate, or glutathione. We thus propose that VAV1-dependent regulation of GLS1 KGA provides a reserve capacity for glutamine metabolism and glutathione production in invasive cancer cells through assembly in the same complex, though cannot specify if there is a direct interaction.

In addition, we speculate that VAV1 also regulates GLS1 KGA localization and function through signaling events independent of binding. To this point, both the CH and SH2 domains of VAV1, known adaptor domains essential for signaling in T cells, are required for mitochondrial localization of GLS1 KGA. While we and others have shown that VAV1 increases oncogenic transformation, tumor progression, proliferation, and invasion through its function as a guanine nucleotide exchange factor (GEF), here we report that VAV1 is in a close proximity association with GLS1 KGA and modulates its localization through a GEF-independent mechanism. SH2 and SH3 domains are well-known protein-protein interaction domains and mediators of the MAPK/ERK pathway. In T cells, the VAV1 Calponin Homology domain (CH) regulates Ca^2+^ mobilization and mediates NFAT, AP-1, and NF-κB transcriptional activity^44,65^. These are particularly relevant as NF-κB is a redox-sensitive transcription factor and the signaling pathways activated in oxidative stress and lipid peroxidation^86^. A link between VAV1 and redox regulation has not previously been demonstrated, though could be of critical importance in both tumor cells and immune cells. While the GEF-independent functions of VAV1 including the role of its adapter domains have not been investigated thoroughly outside of immune cells, this suggests VAV1 action in potent upstream pathways can integrate oncogenic signaling, metabolic adaptation, and invasive migration.

While metabolic rewiring is one of the emerging hallmarks of cancer metastasis, its precise regulatory roles in invasion, migration, and the distinct stages of metastatic progression remain insufficiently understood. Recent studies indicate that invasive cells undergo dynamic metabolic rewiring that provides adaptation to the shifting microenvironments encountered throughout metastatic progression^87,88^, and increasing evidence suggests the metabolic drivers of metastasis are distinct from those driving proliferation^87–89^. Glutamine and glutamate have been implicated in tumor cell invasion through energetics, glutamate signaling, and glutamylation^90–92^. Thus, therapeutic strategies to target glutamine/glutamate metabolism in tumor cells must also consider the effects on metastatic invasion. A more comprehensive understanding of tumor metabolism and its regulation during the metastatic process will be essential to minimize evasion of metabolic targeted therapies.

In addition to metabolic plasticity at distinct states of tumor progression and metastasis, metabolic plasticity and heterogeneity are emerging as key regulators of the tumor microenvironment. While this study focuses on the ectopic expression of VAV1 in tumor cells, VAV1 is classically characterized as an essential regulator of immune cell development and activation. Future studies will investigate how VAV1-dependent metabolic rewiring controls the pro-invasive inflammatory tumor microenvironment and reshapes immune activation and infiltration through its role in tumor-associated immune cells.

Together, these findings suggest that VAV1 has a direct regulation on glutamine catabolism through GLS1 KGA, which may create a metabolic vulnerability in VAV1-positive tumors, making them particularly dependent on glutamine. Mechanistically, this balance is abolished either by the depletion of VAV1, disruption of VAV1’s CH or SH2 domains, or by disrupting the Ankyrin domains of GLS1 KGA. This regulation ultimately restrains macropinocytosis and promotes cellular invasiveness. Targeting this regulatory hub induces multiple cellular stresses including accumulation of ROS, loss of mitochondrial integrity, and disruption of redox balance. Therefore, this study provides new insight into metabolic rewiring of PDAC cells by integrating glutamine metabolism with nutrient scavenging and metastatic invasion.

### Limitations of the Study

A particular challenge of studying tumor cell metabolism is the complexity induced by the evolving tumor microenvironment. Studying isolated tumor cells can reveal mechanistic insights but does not capture cross-talk with other cell types or changes during disease progression. This study focuses on Vav1-dependent pathways in pancreatic tumor cells, but it is not yet clear if these functions are also in place in immune cells.

## MATERIALS AND METHODS

### Cell lines and culture conditions

Human pancreatic ductal adenocarcinoma cell lines DAN-G, PANC-1, and MIA PaCa-2, and the murine pancreatic ductal adenocarcinoma cell line mKPC were cultured in DMEM (Corning). The human pancreatic ductal adenocarcinoma cell line Panc 04.03 was cultured in RPMI (Corning). All media were supplemented with 50 U/ml penicillin/streptomycin (Gibco) and 10% fetal bovine serum (Corning). Cell lines were obtained from ATCC (PANC-1, MIA PaCa-2), DSMZ (DAN-G), or kindly provided by Dr. David Tuveson (mKPC T4–2D; Cold Spring Harbor Laboratory)^93^. Cells were routinely tested for mycoplasma contamination using MycoAlert® Mycoplasma Detection Kit (Lonza) and were authenticated by IDEXX.

### Transient transfection with siRNAs and overexpression vectors

siRNAs were purchased from Dharmacon and the sequences are provided in the STAR★Methods. MIA PaCa-2, mKPC (200,000 cells /well) and DAN-G, PANC-1, Panc 04.03 (250,000 cells/well) cells were seeded in 6-well cell culture plates with their growth medium (without P/S) and Opti-MEM™ (Gibco) (1:3 dilution) and incubated overnight. Following that, cells were transfected with three different siRNAs targeting VAV1 (#1 custom siRNA^94^, #2 and #3 designed by Dharmacon) at a final concentration of 20 nM using Lipofectamine™ RNAiMAX (Invitrogen). Nontargeting siRNA (siCtrl, Dharmacon) was used as a control. Knockdowns were validated by western blot. Lipofectamine™ 2000 (Invitrogen) or 3000 (Invitrogen) was used for plasmid transfections. VAV1 was stably overexpressed in mKPC cells using a lentiviral expression system using pLenti-Flag-VAV1 or empty vector control. Lentivirally transduced cells were selected with Blasticidin (5 µg/ml). pcDNA3.1D V5-His-TOPO-KGA.wt was a gift from Sandra Martha Gomes Dias (Addgene plasmid # 110332)^27^. Wild type and mutant VAV1 plasmids were kindly provided by Dr. Daniel Billadeau (Mayo Clinic).

### Western blotting

Protein isolation and Western blotting were done as previously described. Briefly, RIPA buffer (150 mM NaCl, 50 mM Tris base pH 8.0, 0.5% sodium deoxycholate, 1% NP-40, 0.1% SDS) supplemented with 1X protease inhibitors (Millipore Sigma) and phosphatase inhibitor cocktail (Thermo Fisher Scientific) was used to isolate total protein lysate. Protein concentrations were measured using the BCA Protein Assay Reagent Kit (Thermo Fisher Scientific). Samples were diluted with 2X loading dye (Bio-Rad) supplemented with 2-mercaptoethanol and denatured at 95°C for 5 minutes. Equal amounts of protein (15–20 μg) were separated using 4-20% Mini-PROTEAN® TGX™ Precast Protein gels (Bio-Rad). Separated proteins were transferred to PVDF 0.45µM membrane (Millipore Sigma) using a Trans-Blot turbo transfer system (Bio-Rad) and incubated with primary antibodies listed in the STAR★Methods. HRP-conjugated anti-mouse or anti-rabbit IgG antibodies (Invitrogen) were used as secondary antibodies, and signals were detected by SuperSignal™ West Pico Plus enhanced chemiluminescence (ECL) (Thermo Fisher Scientific) prime western blot detection reagent. Images were acquired using Azure 500 Imaging System (Azure Biosystems). Protein band intensities were quantified using Image J (FIJI) or Azure software.

### Mitochondrial fractionation

To enrich the mitochondrial subcellular fraction from cells, a Mitochondrial Isolation kit (Stemcell Technologies) was used. Briefly, cell pellets were resuspended with the kit’s isolation buffer and incubated for 10 minutes on ice. Thereafter, reagent-based separation was performed using the kit’s homogenization reagent, briefly vortexed and incubated for 10 minutes on ice. After that, the samples were centrifuged at 7000xg for 10 minutes at 4°C, and the supernatant cytoplasmic fraction was collected and set aside. The pellets were resuspended with isolation buffer and the centrifugation repeated. The supernatant was discarded and the pellet, which was the mitochondrial fraction, was solubilized with RIPA buffer. Cytoplasmic fractions were validated with β-actin and mitochondrial fractions were validated with COXIV protein.

### Immunoprecipitation

For immunoprecipitation of GLS1 KGA for post-translational modification (PTM) analysis, cells were lysed in lysis buffer (50 mM Tris HCl, PH 8.0,150 mM NaCl, 1% NP-40, 0.5% Sodium deoxycholate, 0.1% SDS with protease and phosphatase inhibitor) and centrifuged at 16.000xg for 10 minutes after a short sonication. 5-6 mg protein for each condition were pre-cleared with beads for 30 min, then incubated with antibody (KGA-specific GLS1) overnight at 4°C on a rotator, following by addition of Sepharose™ Protein A beads (Rockland Immunochemicals) for 4 hours at 4°C on the rotator. Beads were washed and resuspended in 4X SDS sample loading buffer, boiled for 4 min at 95°C and loaded onto 10% SDS PAGE gels.

### Immunofluorescence staining

MIA PaCa-2, mKPC (200,000 cells /well), or DAN-G, PANC-1, or Panc 04.03 (250,000 cells/well) cells were seeded on glass coverslip in 6-well cell culture plates and incubated overnight prior to transfection with siRNA (for 72 hours) or overexpression plasmid (for 48 hours). Cells were fixed with fixation buffer (containing 0.1M PIPES pH 6.9, 1mM EGTA, 3mM MgSO_4_, 3% formaldehyde) for 20 min and permeabilized with permeabilization buffer (0.1 % Triton X-100 in D-PBS) for 3 min at room temperature. The cells were then blocked for 1 hour in blocking buffer (including 5% goat serum), incubated with primary antibodies in blocking buffer for overnight at 4°C, and incubated with secondary antibodies in blocking buffer for 1 hour at 37°C in the dark. Primary and secondary antibodies are provided in the STAR**★**Methods. Cells were also counterstained with Hoechst 33342 (Invitrogen) for 5 min (1:2500 dilution) at room temperature. The coverslips were mounted on slides using Prolong™ Glass mounting (Invitrogen) and imaged using a Zeiss LSM 980 confocal laser scanning microscope with a 63x oil objective lens, Zeiss LSM 780 confocal laser microscope with a 40x oil objective lens or Nikon ECLIPSE Ti2-e epi-fluorescence inverted microscope with 60XS oil objective lens. Colocalization was measured using a Manders coefficient in FIJI and data are presented as Superplots. Individual cell values are shown, and statistics were calculated on the means of each biological replicate rather than individual cell values.

### Reverse transcription and quantitative polymerase chain reaction (RT-qPCR)

Total RNA was isolated using the PureLink^TM^ RNA Mini Kit (Invitrogen) and then reverse transcribed with iScript Reverse Transcription Supermix (Bio-Rad). Real-Time PCR was performed on a QuantStudio^TM^3 Real-Time PCR System (Applied Biosystem) using PowerTrack^TM^ SYBR Green Master Mix (Applied Biosystems) and gene-specific RT-qPCR primers, and cDNA (diluted 1:25) in a 20 µl reaction mixture as per the manufacturer’s protocol. The sequences of the qPCR primers are provided in the STAR**★**Methods. For data analysis, the ΔΔCT method was utilized using Excel (Microsoft Office 365).

### Macropinocytosis

Cells were seeded on glass coverslips in 6-well cell culture plates and incubated overnight. After treatments or transfection as described above, cells were serum-starved overnight. Fresh media (without phenol red) including FBS and 1 mg/mL 70,000 MW TMR-Dextran (Invitrogen) was added and coverslips were incubated for 30 minutes 37°C. The cells were washed 3 times fixed as above for 20 min. After fixation, if immunofluorescence was needed to identify transfected cells, cells were permeabilized with 1X Saponin permeabilization buffer (Thermo Scientific) for 3 min at room temperature. Next, the samples were blocked for 1 hour in blocking buffer (including 5% goat serum, 5% glycerol, 0.04% Na-azide in D-PBS) and then incubated with primary antibodies in blocking buffer for overnight at 4°C. Following secondary antibody incubation and nuclear staining with Hoechst dye, coverslips were mounted and imaged with a Zeiss LSM980 confocal microscope. Quantitation of dextran uptake was performed using the Analyze particle function in ImageJ where the total particle or area per cell was measured^40^. At least ten different fields were randomly selected from each independent replicate per condition for quantitation. Mean values for each trial are shown.

### Reverse phase protein array (RPPA)

RPPA assays were performed by the Antibody-based Proteomics Core at Baylor College of Medicine as described^95,96^. DAN-G cells were transfected with nontargeting or VAV1 siRNA (siVav1 #1 and #2, 2 replicates per siRNA, for a total of 4 independent biological replicates). Protein lysates from cultured cells were prepared using modified TPER buffer with protease and phosphatase inhibitors, diluted to 0.5 mg/mL, and denatured. Samples were arrayed in triplicate onto nitrocellulose slides using a Quanterix 2470 Arrayer and probed on an Autolink 48 stainer with 294 antibodies targeting total and phosphorylated proteins. Detection used biotin–streptavidin IRDye680, and total protein was assessed by Sypro Ruby staining. Slides were scanned (GenePix 4400AL), background-subtracted, and normalized to total protein. Antibodies not meeting quality criteria were repeated or excluded as described^97^ with modification. Specifically, median signal intensity (SI) of technical replicates for each sample is used for subsequent statistical analyses. Antibodies with SI <200 across all samples are filtered out. Antibodies with CV >25% in technical triplicate were carefully evaluated and might also be excluded from further analysis.

### Glutamine/Glutamate measurement assay

Intracellular and extracellular glutamine and glutamate levels were measured using the Glutamine/Glutamate-Glo™ Assay (Promega) according to the manufacturer’s instructions. For extracellular measurements, cell culture media was collected and used for analysis. For intracellular measurements, cells were lysed with inactivation Solution I and blocked with Tris Solution I. 25µl aliquots of the samples were analyzed in duplicate in white-walled 96-well plates to determine: i) total glutamine plus glutamate; and ii) glutamate only. Glutamine levels were calculated by subtracting the glutamate signal from the total signal (glutamine + glutamate). Luminescence was measured using a GloMax® 96 Microplate Luminometer (Promega).

### Glutaminase activity assay

Glutaminase enzyme activity was measured using the Glutaminase activity assay kit (Cayman Chemical) according to the manufacturer’s instructions. Briefly, glutaminase activity was detected in cell lysates using the Glutamine/Glutamate developer enzyme mix, which detects levels of glutamate produced by glutaminase in the presence of the MaxiProbe Development mix. Colorimetric signals were quantified by absorbance at 570 nm once every minute for 20 minutes using an Infinite® M Plex multimode microplate reader (Tecan).

### Side-directed mutagenesis and Gibson assembly

Site directed mutagenesis was used to generate mutated forms of GLS1 KGA. For deletion of mitochondrial localization, Gibson cloning was used to delete residues 1-16 or 1-85 on human GLS1 KGA-V5 using a BamHI/NotI digest of the backbone plasmid. The resulting plasmids were validated by sequencing. For mutations in the ankyrin repeats and of phosphorylation sites, the parent plasmid backbone was digested with AgeI-HF and EcoRI-HF in CutSmart buffer and dephosphorylated using Quick CIP (NEB) at 37°C for 45 min. The digested backbone was purified using QIAquick PCR & Gel Cleanup Kit (Qiagen) according to the manufacturer’s instructions. Complementary oligonucleotides were resuspended in 1× TE buffer to a final concentration of 100 µM. Oligos were phosphorylated using T4 polynucleotide kinase at 37°C for 30 min, followed by annealing through heating at 98°C for 5 min. Annealed oligonucleotides were diluted and ligated into the digested plasmid backbone using T4 DNA ligase at 4°C overnight. Negative control ligations lacking insert were included. Ligation products were subsequently transformed into competent bacterial cells. Selected colonies were transferred into cultures in LB and plasmid isolation was performed using Plasmid Plus Maxi Kit (Qiagen) according to the manufacturer’s instructions. Clones were validated with whole plasmid sequencing (GeneWiz or Plasmidsaurus).

To express EGFP in cells expressing GLS1 KGA constructs, a Gibson assembly reaction was performed to insert EGFP separately under the control of a distinct SV40 promoter into pcDNA3.1D-V5-His-TOPO-GLS KGA WT or mutant backbone. EGFP was amplified using Platinum™ SuperFi II PCR Master Mixes (Invitrogen) for 35 cycles with a 1 min 55 sec extension PCR step. PCR products were validated by agarose gel electrophoresis and purified using magnetic bead-based cleanup. Insert and linearized vector fragments containing overlapping homologous sequences were assembled using NEBuilder® HiFi DNA Assembly Master Mix (NEB) and incubated at 50°C for 15 minutes. The resulting plasmid containing the EGFP insert was subsequently transformed into competent cells and validated by whole plasmid sequencing.

### Intracellular ROS (H2DCDFA) assay

Cells were seeded at 25,000 cells per well in black-walled 96-well plates. The next day, the cells were incubated with H2DCFDA (Invitrogen) at 5µM in phenol-red free media for 45 minutes. Kinetic measurements were performed every 15 minutes for 120 minutes (Ex/Em: ∼493/522 nm) using an Infinite® M Plex multimode microplate reader (Tecan). 1 mM H₂O₂ was used as a positive control and/or 5 mM NAC (N-acetylcysteine) was used as negative control.

### Intracellular ROS (CellROX) and Mitochondrial ROS (MitoSOX) assays

Cells were incubated with MitoSOX™ Red Mitochondrial Superoxide Indicator (1 µM, Invitrogen) or CellROX™ Deep Red Reagent (2.5 µM, Invitrogen) for 30 minutes in phenol-red free media. Samples were washed once with PBS, trypsinized, and the reaction stopped with DMEM containing 2% BSA (phenol red & FBS free). After washing, the cells were resuspended in 400 µl FACS buffer (Rockland Immunochemicals) containing 1 µM SYTOX™ Blue Dead Cell Stain (Invitrogen) incubated for 15 minutes at RT. Subsequently, flow cytometry analysis was performed by the Mayo Clinic Cell Analysis Core Facility on a LSRFortessa. Ex/Em: 444/480 nm was used for SYTOX-Blue, Ex/Em: 355/610 nm was used for MitoSOX-Red and Ex/Em: 640/665 nm was used for CellROX-Deep Red gating. As positive control, 10 µM Stauorosporine was used for SYTOX-Blue, 1 µM Rotenone was used for MitoSOX-Red and 1 mM H₂O₂ was used for CellROX-Deep Red by treating for 30 minutes before staining. Data were processed and analyzed with FlowJo software (v10.10.1) (BD Life Sciences). ≥10.000 events were counted for flow cytometry-based experiments.

### Lipid peroxidation assay

DAN-G cells were seeded in 6-well plates at a density of 2×10^5^ cells/well and transfected with siCtrl or siVAV1. All conditions were divided into three groups: DMSO control, 1 µM RSL3 (inhibits GPX4, Selleck Chemicals), and 1 µM RSL3 + 1 µM Ferrostatin (radical-trapping anti-oxidant, Sigma Aldrich) and treated for 6 h. In rescue conditions, cells were pre-treated with ferrostatin for 1h. After drug treatment, cells were stained with 2.5 µM BODIPY™ 581/591 C11 (Invitrogen) as a lipid peroxidation sensor for 20 min at 37°C. Following staining, culture medium containing floating cells was collected, and then combined with trypsinized adherent cells. Neutralization was performed with phenol-red free media containing 2% BSA. After centrifugation, cell pellets were resuspended with FACS buffer. Lipid peroxidation levels were quantified by flow cytometry by the Mayo Clinic Cell Analysis Core Facility on a LSRFortessa using the FITC channel (oxidized BODIPY C11) and are expressed as a ratio to the non-oxidized form. Unstained samples were used to set instrument settings and determine cellular autofluorescence. Data were processed and analyzed with FlowJo software (v10.10.1) (BD Life Sciences). ≥10.000 events were counted for flow cytometry-based experiments.

### Glutathione (GSH) assay

To measure glutathione expression the GSH-Glo™ Glutathione Assay (Promega) was utilized. Cells were seeded in 6-well plates for transfection. 24 hours before endpoint, cells were trypsinized, counted, and replated at 2×10^4^ in white-walled 96-well plates. GSH was measured according to the manufacturer’s instruction. The luminescence signal was measured using an Infinite® M Plex multimode microplate reader (Tecan).

### Proximity Ligation Assay (PLA)

Protein–protein interactions (typically within 40 nm using rolling circle amplification) were analyzed using the Duolink® In Situ Detection Red Reagent (Sigma-Aldrich) according to the manufacturer’s instructions. Cells cultured on glass coverslips were fixed with 4% paraformaldehyde for 10–20 min at room temperature and permeabilized with 0.1% Triton X-100 in PBS for 5 min. After blocking with Duolink blocking solution for 1 h at 37°C, samples were incubated overnight at 4°C with primary antibodies (V5(mouse, Cell Signaling)/Vav1(Rabbit, Proteintech) or GLS1 KGA (Rabbit, Proteintech)/Vav1(Mouse, Sigma) raised in different species. Following washes, cells were incubated with specific PLA probes (Anti-rabbit PLUS and anti-mouse MINUS) for 1 h at 37°C. Ligation was performed for 30 min at 37°C, followed by rolling-circle amplification using polymerase for 100 min at 37°C. Before mounting samples were incubated with anti-FLAG (conjugated with DyLight® 488, Abcam) antibody for overnight at 4 °C to identify transfected cells. Nuclei were counterstained with DAPI-containing mounting medium, and coverslips were mounted onto glass slides. PLA fluorescence signals were visualized using a Zeiss LSM980 confocal microscope under identical acquisition settings for all samples. Quantification of PLA puncta was performed using ImageJ software using the Analyze Particles function and the total number of PLA puncta was normalized per transfected cells. At least ten different fields were randomly selected and quantified per condition from at least three independent experiments. Between 13-44 cells were quantified per condition in each independent biological replicate. Mean values for each trial are shown.

### Metabolite extraction for tracing analyses of ^13^C_5_-glutamine and ^15^N-glutamine

DAN-G cells were cultured in glutamine-free DMEM media (Gibco) + 10% dialyzed FBS (Gibco) + 1% P/S with ^13^C**_5_**- or ^15^N (amide)-labelled glutamine (Cambridge Isotope Laboratories) at a final concentration of 0.3 mg/ml overnight. Subsequently, cells were trypsinized, washed, pelleted, and snap frozen in liquid nitrogen. For metabolic tracing analysis of ^13^C_5_-glutamine, metabolites were extracted from cells with 80% (V/V) ice-cold methanol. Lysates were spun at 15,000 rpm for 10 min at 4°C to remove protein debris and metabolites were dried under N_2_ gas and subjected to derivatization for Gas Chromatography-Mass Spectrometry (GC-MS). For tracing analysis of ^15^N-glutamine, metabolites were extracted with 2.5% 5-sulfosalicylic acid (SSA) and directly subjected to Liquid Chromatography-Mass Spectrometry (LC-MS) analysis.

### GC-MS analysis of TCA cycle metabolites and amino acids

Extracted and dried metabolite were dissolved in 75 µl of DMF, derivatized with 75 µl of MTBSTFA + 1% TBDMCS (REGIS, 270144) for 30 min at room temperature and then analyzed by an Agilent 7890B GC System coupled to a 5977A mass detector. 3μL of derivatized sample were injected into an Agilent HP-5ms Ultra Inert column, and the GC oven temperature increased at 15°C/min up to 215°C, followed by 5°C/min up to 260°C, and finally at 25°C/min up to 325°C. The MS was operated in split-less mode with electron impact mode at 70 eV. Mass range of 50-700 was analyzed, recorded at 1,562 mass units/second. Mass spec data were analyzed using Agilent MassHunter Workstation Analysis and Agilent MSD ChemStation Data Analysis softwares. IsoPat2 software was used to adjust for natural abundance^98^. The following metabolites were detected as TBDMS derivatives: glutamate (*m/z* 432-437), succinate (m/z 289-293), fumarate (m/z 287-291), malate (419-423), aspartate (418-422), citrate (*m/z* 591-597).

### LC-MS analysis of ATP

Cellular metabolites extracted with SSA were centrifuged at 17,000 x g at 4°C for 5 minutes, and the supernatants were analyzed with a 1260 Infinity II HPLC coupled to an Agilent 6150 single quadrupole LC/MS as performed previously^99^. The mass spectrometer was operated in selected ion monitoring (SIM) positive ion mode. The retention time and position of the peaks were confirmed using pure standard compounds freshly prepared in LCMS-grade water. The peak area/height was quantified using Agilent ChemStation. IsoPat2 software was used to adjust for natural abundance as previously performed. The mass to charge ratio (m/z) of the following ions were detected: ATP (m/z 508-12).

### LC-MS analysis of GSH and GSSG

siNT, siVAV#1, and siVAV#2 cells were seeded and harvested 2 x 10^6^ cells per sample. 200 µL extraction buffer consisting of 2.5% 5-sulfosalicylic acid (SSA), 10 mM N-ethylmaleimide (NEM) and 1μg of ¹³C₂,¹⁵N-GSH per sample was added to the harvested cells and vortexed to extract GSH and GSSG, and crude metabolites were centrifuged to remove cell debris. After centrifugation, supernatants were subjected to LC-MS analysis. Chromatographic separation was performed using an Agilent InfinityLab Poroshell 120 EC-C18 analytical column (3.0 × 50 mm, 2.7-micron) at 40 °C. The elution gradient consisted of 0.1% formic acid in LC-MS-grade water (A) and 0.1% formic acid in LC-MS-grade acetonitrile (B) at a flow rate of 0.3 ml/min for a total run time of 19 min. The elution began at 100% A and was held for 2 min. B was then increased to 60% and held for 5 min. At 9 min, B returned to 0%, and the run continued at 100% A until 19 min. The auto-sampler temperature was maintained at 12 °C. The mass spectrometer was operated in selected ion monitoring (SIM), positive ion mode with the capillary voltage set to 3.5 kV and the nozzle voltage set to 2 Kv. The retention times of the peaks were confirmed using freshly prepared pure standard compounds in LC-MS-grade water. The peak area/height was quantified using Agilent Chemstation. The mass to charge ratio (m/z) of the following ions were detected: GSH (m/z 308), ¹³C₂,¹⁵N-GSH (m/z 311), GSSG (m/z 613).

### Transwell invasion assay

Transwell migration assays were performed as described previously. Briefly, 3 × 10^5^ cells were seeded in the upper chamber of 8μm pore transwell filters (Corning) coated with 5mg/ml Matrigel (Corning) in 0.1% FBS media (1:5 diluted, final Matrigel concentration is 1mg/ml) and allowed to invade into the lower chamber containing media supplemented with 10% FBS. Filters were cut and fixed with fixation buffer (containing 0.1M PIPES pH 6.9, 1mM EGTA, 3mM MgSO4, 3% formaldehyde) followed by immunofluorescence and/or nuclear staining on both the top and bottom and then mounted on slides. The filters were imaged by confocal microscopy to distinguish the cells on the top (uninvaded) and bottom (invaded) of the filter. 10 random fields are scored per filter, with at least 30 cells per field; thus, at least 300 cells were scored per condition in each experiment. Invaded cells and uninvaded cells are counted per field and presented as percent invaded cells.

The glutamine mimetic and antagonist 6-diazo-5-oxo-L-norleucine (DON) (Sigma-Aldrich) was dissolved in 100% DMSO to yield a stock concentration of 10 mM and used at a working concentration of 0.1 µM. CB-839 (GLS1 inhibitor, Telaglenastat, Cayman Chemicals) was dissolved in DMSO to yield a stock concentration of 10 mM and used at a working concentration of 10 µM. Cells were pre-treated with drugs for 4 hours prior followed by counting and seeding into transwells. Drugs were added to both top and bottom chambers for the duration of the experiment (PANC-1: 24 hours, DAN-G: 48 hours before fixation).

### Post-translational modification (PTM) analysis

Mass spectrometry and PTM analysis was performed by the Mayo Clinic Proteomics Core Facility. After immunoprecipitation as described above, gel bands were cut into small cubes. To remove the silver ions, gel pieces were incubated in a freshly prepared 1:1 mixture of 30mM K_3_Fe (CN)_6_ / 100mM Na_2_S_2_O_3_ at room temperature until gel pieces look clear. The destained gel pieces were washed three times with ultra-pure water, following dehydration in 100% ACN. Proteins were reduced by 25mM TCEP in 50mM Tris pH 8.2 for 30min at 60°C and alkylated with 10mM IAA in 50mM Tris pH 8.2 for 30min in the dark. After washing with 25mM Tris pH 8.2 and dehydration with ACN, gels pieces were rehydrated using 50ul of trypsin / LysC solution (0.0025ug/ul / 25mM Tris pH 8.2 /0.0002% Zwittergent 316) and incubated overnight at 37°C. The reaction was quenched by the addition of 8uL of 10% TFA to achieve a final pH to 2-3. Transferred all digested solution into autosampler vail and dried via vacuum centrifugation. Extracted peptides were analyzed by nano-ESI-LC/MS/MS with an ThermoScientific Orbtrap Exploris 480 mass spectrometer coupled to a Vanquish Neo nano-LC system. The digest mixtures were loaded onto a Pep Map C18 trap (300um x 5mm) (Thermo) and peptides separated with an IonOpticks Ulimate TS C18,75um x 25cm column with using a gradient with solvent A (2% ACN, 0.2% formic acid, in water) and solvent B (80% ACN, 10% IPA, 0.2% formic acid, in water) as follows: 0-90 min, 3-35% B gradient curve 6; 90-100 min, 40-90% B gradient; 100-105 minutes, 90% B; followed by column equilibration, all at a flow rate of 300nL/min. The mass spectrometry data was acquired in data dependent acquisition mode with 2 second cycle time. The MS1 survey scan range was 350-1600 m/z with a resolution of 120,000 (@200m/z) with the automatic gain control (AGC) set to 2×106 ions (200%) and the ion inject time set to 50ms. Precursor ions in the scan range of 350-1600 m/z, with positive charge states from 2-5, were sequentially selected with an isolation window of 1.2 m/z and fragmented with high energy collisional dissociation (HCD) with an NCE setting of 30% and scanned at resolution 15,000 with the AGC setting at 80% (8×104 ions) and the ion inject time set to 60ms. The dynamic exclusion feature was used to prevent any ion within a 20ppm window of the selected ion, from being chosen again for MS/MS fragmentation for at least 30 seconds. The raw data was processed with Proteome Discoverer (3.1) using Sequest HT search engine against the Swissprot human database, (UniProt.com; ver. 2024_04), requiring full trypsin specificity and with carbamidomethyl cysteine as a fixed modification and oxidized methionine and protein N-terminal acetylation as variable mods. Apart from common modifications additional modifications Phosphorylation (S, T, Y) Ubiquitination (K), Acetylation (K), Glutamylation (E) and Lactylation (K) were also searched for variable modifications. Protein and peptide identifications were filtered at a 1% false discovery rate.

### TMRE mitochondrial membrane potential analysis

Mitochondrial membrane potential (ΔΨm) was assessed using the TMRE-Mitochondrial Membrane Potential Assay Kit (Abcam). Following transfection, cells were seeded on 35 mm dishes for microscopy and in 96-well plates for spectral analysis. The next day, cells were incubated with TMRE (for microscopy 100 nM, for the microplate reader 500 nM) in culture medium for 20 minutes at 37°C. After incubation, cells were washed with PBS and rapidly imaged using a Nikon ECLIPSE Ti2-e epifluorescence inverted microscope with 63XS oil objective for representative images, or quantified using an Infinite® M Plex multimode microplate reader (Tecan). TMRE fluorescence intensity (excitation/emission: 549/575 nm) was measured as an indicator of mitochondrial membrane potential. FCCP (carbonyl cyanide-4-(trifluoromethoxy)phenylhydrazone) at 20 µM was used as a positive control for mitochondrial depolarization. Decreased TMRE fluorescence indicated loss of mitochondrial membrane potential. Data were expressed as mean fluorescence intensity of change relative to control.

### Seahorse mitochondrial stress test

Oxygen consumption rate (OCR) measurement was performed using a Seahorse Bioscience XF96 analyzer with an XF Cell Mito Stress Test Kit (Agilent Technologies). Transfected cells were counted 24 hours before the day of the experiment and were seeded (2.5×10^4^/well) in a 96-well XF cell culture microplate and incubated for 1 hour RT inside the biological safety cabinet to prevent edge effect. Before starting the experiment, cell densities were determined by imaging using a Nikon ECLIPSE Ti2-e epi-fluorescence inverted microscope for normalization. For the mito stress test, cells were treated with 1.5 μM oligomycin, 1.75 μM carbonyl cyanide 4-(trifluoromethoxy) phenylhydrazone (FCCP) and 0.5 μM rotenone/antimycin A. Seahorse analysis was performed according to the manufacturer’s instructions.

### RNA sequencing

PANC-1 cells were transiently transfected with empty vector or VAV1-FLAG. Three independent biological replicates were harvested and RNA was isolated using RNeasy (QIAGEN). The Mayo Clinic Genome Analysis Core Facility prepared the samples using the Illumina TruSeq mRNA Library Prep Kit. All six libraries were pooled and loaded into one lane of an Illumina HiSeq 4000, running with 100 bp paired end reads. Primary and secondary analysis were performed by the Mayo Clinic Biostatistics Core to align the reads to the human genome and differentially expressed genes.

### Bioinformatics and statistical analyses

CCLE RNA-seq^45^ and metabolomic^49^ data were downloaded using the Broad DepMap Portal^100^. Clinical Proteomic Tumor Analysis Consortium (CPTAC) dataset ^50^ analysis was performed using cBioPortal^101,102^. Metabolomic set enrichment (MSEA) analysis was performed using the MetaboAnalyst v6.0 online tool^48^. Gene set enrichment analysis (GSEA) performed by GSEA software with MSigDB gene sets using default parameters ^46,47^.

All image quantification was carried out in Image J (FIJI) with further calculations carried out in Microsoft Excel. Western blot protein band intensities were quantified in FIJI or the Azure software. Statistical analyses were performed with GraphPad Prism (v11.0.0 (153)). For Manders colocalization values, data are shown as Superplots. All individual cell values are shown, with mean values in larger circles for each biological replicate. Mean values from individual biological replicates were used for statistical analysis. All statistical tests were performed on untransformed data and do not include technical replicates in the sample size; normalized data is shown for display purposes only. Independent biological replicates were paired in lieu of normalization to account for run-to-run variability. Data sets containing two groups were analyzed with a paired, two-tailed student’s t test. Data sets containing greater than two groups were analyzed with a repeated measure one way ANOVA followed by a Dunnett’s multiple comparisons test. Data sets with multiple groups and multiple treatments per group were analyzed by a repeated measure two-way ANOVA followed by a Sidak’s multiple comparison test. All data was assumed to be Gaussian, and sphericity was assumed for all data analyzed by ANVOA. Controls that provide the detectable range of an assay were excluded from statistical analysis to isolate biological differences. A minimum of three biological replicates were performed for all statistically analyzed data, with the sample size noted for each experiment. Individual data points are shown.

### Resource Availability

Requests for further information and resources should be directed to and will be fulfilled by the lead contact: Gina L. Razidlo. Plasmids generated in this study are available from the lead contact with a completed materials transfer agreement. RNA sequencing data are deposited in the Sequence Read Archive (SRA) as BioProject: PRJNA1535048. Proteomic data are deposited in PRIDE - PRoteomics IDEntifications Database: 1-20260930-220551-1000009644. Metabolite mass spectrometry data are deposited in MetaboLights MTBLS15892.

### Author Contributions

Conceptualization: MEG, ERDC, MAM, GLR. Formal analysis: MEG, ERDC, KMJ, ER, GLR. Funding acquisition: SH, MAM, GLR. Investigation: MEG, ERDC, KMJ, JC, OLGR, AB, AMZ, ELR, YL, JR, TH, GLR. Project Administration: SH, DP, MCS, TH, MAM, GLR. Writing – original draft: MEG, GLR. Writing – review & editing: MEG, ERDC, KMJ, JC, OLGR, AB, AMZ, ELR, YL, JR, SH, DP, MCS, TH, MAM, GLR.

## Acknowledgements

This research was supported by NCI R01 CA294653 (GLR and MAM), R01 CA104125 (GLR and MAM), the Mayo Clinic Center for Cell Signaling in Gastroenterology (P30 DK084567), the Mayo Clinic Comprehensive Cancer Center (P30 CA015083), S10 OD028633, and the Mayo Clinic Center for Biomedical Discovery. This work was partially supported by Cancer Prevention & Research Institute of Texas Proteomics & Metabolomics Core Facility Support Award (RP210227) and the Dan L. Duncan Cancer Center and the NCI Cancer Center Support Grant (P30CA125123) to the Antibody-based Proteomics Core/Shared Resource and NIH S10 award (S10OD028648, SH). We thank Drs. Zhongcheng Shi, Yuan Yao, and Mr. Michael Nguyen from the Antibody-based Proteomics Core/Shared Resource for their technical assistance in performing RPPA experiments. We thank Drs. Cristian Coarfa, Sandra L. Grimm, and Mr. Tanmay Gandhi for RPPA data processing and normalization, and Dr. John Hawse for technical support. We gratefully acknowledge members of the Razidlo and McNiven laboratories for helpful discussions including Shaun Weller, Eugene Krueger, Roseanne Nooren, Maxwell Marley; and Rachel Yang, Zacharias Anastasiadis, Peyton Classon, Ankit Chhoda, and Yong H. Han for experimental and technical support. We acknowledge the Mayo Clinic Cell Analysis Core Facility, the Mayo Clinic Genome Analysis Core, Daniel O’Brien, and the Mayo Clinic Proteomics Core Facility for experimental support.

## REFERENCES

1. Perera, R.M., and Bardeesy, N. (2015). Pancreatic Cancer Metabolism: Breaking It Down to Build It Back Up. Cancer Discov 5, 1247–1261. 10.1158/2159-8290.CD-15-0671.

2. Pavlova, N.N., and Thompson, C.B. (2016). The Emerging Hallmarks of Cancer Metabolism. Cell Metab 23, 27–47. 10.1016/j.cmet.2015.12.006.

3. De Santis, M.C., Bockorny, B., Hirsch, E., Cappello, P., and Martini, M. (2024). Exploiting pancreatic cancer metabolism: challenges and opportunities. Trends Mol Med 30, 592–604. 10.1016/j.molmed.2024.03.008.

4. Bandi, D.S.R., Sarvesh, S., Farran, B., Nagaraju, G.P., and El-Rayes, B.F. (2023). Targeting the metabolism and immune system in pancreatic ductal adenocarcinoma: Insights and future directions. Cytokine Growth Factor Rev 71-72, 26–39. 10.1016/j.cytogfr.2023.06.006.

5. Li, J.T., Wang, Y.P., Yin, M., and Lei, Q.Y. (2019). Metabolism remodeling in pancreatic ductal adenocarcinoma. Cell Stress 3, 361–368. 10.15698/cst2019.12.205.

6. Hashimoto, A., and Hashimoto, S. (2024). Plasticity and Tumor Microenvironment in Pancreatic Cancer: Genetic, Metabolic, and Immune Perspectives. Cancers (Basel) 16. 10.3390/cancers16234094.

7. Biancur, D.E., Paulo, J.A., Malachowska, B., Quiles Del Rey, M., Sousa, C.M., Wang, X., Sohn, A.S.W., Chu, G.C., Gygi, S.P., Harper, J.W., et al. (2017). Compensatory metabolic networks in pancreatic cancers upon perturbation of glutamine metabolism. Nat Commun 8, 15965. 10.1038/ncomms15965.

8. Wu, H., Fu, M., Wu, M., Cao, Z., Zhang, Q., and Liu, Z. (2024). Emerging mechanisms and promising approaches in pancreatic cancer metabolism. Cell Death Dis 15, 553. 10.1038/s41419-024-06930-0.

9. Liu, Y.H., Hu, C.M., Hsu, Y.S., and Lee, W.H. (2022). Interplays of glucose metabolism and KRAS mutation in pancreatic ductal adenocarcinoma. Cell Death Dis 13, 817. 10.1038/s41419-022-05259-w.

10. Espiau-Romera, P., Courtois, S., Parejo-Alonso, B., and Sancho, P. (2020). Molecular and Metabolic Subtypes Correspondence for Pancreatic Ductal Adenocarcinoma Classification. J Clin Med 9. 10.3390/jcm9124128.

11. Son, J., Lyssiotis, C.A., Ying, H., Wang, X., Hua, S., Ligorio, M., Perera, R.M., Ferrone, C.R., Mullarky, E., Shyh-Chang, N., et al. (2013). Glutamine supports pancreatic cancer growth through a KRAS-regulated metabolic pathway. Nature 496, 101–105. 10.1038/nature12040.

12. Encarnacion-Rosado, J., Sohn, A.S.W., Biancur, D.E., Lin, E.Y., Osorio-Vasquez, V., Rodrick, T., Gonzalez-Baerga, D., Zhao, E., Yokoyama, Y., Simeone, D.M., et al. (2024). Targeting pancreatic cancer metabolic dependencies through glutamine antagonism. Nat Cancer 5, 85–99. 10.1038/s43018-023-00647-3.

13. Pavlova, N.N., Zhu, J., and Thompson, C.B. (2022). The hallmarks of cancer metabolism: Still emerging. Cell Metab 34, 355–377. 10.1016/j.cmet.2022.01.007.

14. Chen, Y., Tan, L., Gao, J., Lin, C., Wu, F., Li, Y., and Zhang, J. (2023). Targeting glutaminase 1 (GLS1) by small molecules for anticancer therapeutics. Eur J Med Chem 252, 115306. 10.1016/j.ejmech.2023.115306.

15. Jin, J., Byun, J.K., Choi, Y.K., and Park, K.G. (2023). Targeting glutamine metabolism as a therapeutic strategy for cancer. Exp Mol Med 55, 706–715. 10.1038/s12276-023-00971-9.

16. Gouda, M.A., Voss, M.H., Tawbi, H., Gordon, M., Tykodi, S.S., Lam, E.T., Vaishampayan, U., Tannir, N.M., Chaves, J., Nikolinakos, P., et al. (2025). A phase I/II study of the safety and efficacy of telaglenastat (CB-839) in combination with nivolumab in patients with metastatic melanoma, renal cell carcinoma, and non-small-cell lung cancer. ESMO Open 10, 104536. 10.1016/j.esmoop.2025.104536.

17. Oh, M.H., Sun, I.H., Zhao, L., Leone, R.D., Sun, I.M., Xu, W., Collins, S.L., Tam, A.J., Blosser, R.L., Patel, C.H., et al. (2020). Targeting glutamine metabolism enhances tumor-specific immunity by modulating suppressive myeloid cells. J Clin Invest 130, 3865–3884. 10.1172/JCI131859.

18. Zou, W., Han, Z., Wang, Z., and Liu, Q. (2025). Targeting glutamine metabolism as a potential target for cancer treatment. J Exp Clin Cancer Res 44, 180. 10.1186/s13046-025-03430-7.

19. Fan, Y., Xue, H., Li, Z., Huo, M., Gao, H., and Guan, X. (2024). Exploiting the Achilles’ heel of cancer: disrupting glutamine metabolism for effective cancer treatment. Front Pharmacol 15, 1345522. 10.3389/fphar.2024.1345522.

20. Hajihassani, O., Roichman, A., Boyer, J.A., MacArthur, M., Cordova, R., Loftus, A., Boutros, C.S., Hue, J.J., Naji, P., Tahhan, S., et al. (2026). A ketogenic diet sensitizes pancreatic cancer to glutamine metabolism inhibitors. Cell Rep Med 7, 102770. 10.1016/j.xcrm.2026.102770.

21. Chakrabarti, G., Moore, Z.R., Luo, X., Ilcheva, M., Ali, A., Padanad, M., Zhou, Y., Xie, Y., Burma, S., Scaglioni, P.P., et al. (2015). Targeting glutamine metabolism sensitizes pancreatic cancer to PARP-driven metabolic catastrophe induced by ss-lapachone. Cancer Metab 3, 12. 10.1186/s40170-015-0137-1.

22. Huang, J., Zhang, X., Zhang, H., Li, Y., Huang, H., Li, Z., Qiu, Z., Wu, H., Huang, D., Xu, X., and Bian, J. (2025). Addressing Clinical Limitations of Glutaminase Inhibitors: Novel Strategies for Osimertinib-Resistant Lung Cancer by Exploiting Glutamine Metabolic Dependency. Adv Sci (Weinh) 12, e2411479. 10.1002/advs.202411479.

23. Lambies, G., Lee, S.W., Duong-Polk, K., Aza-Blanc, P., Maganti, S., Galapate, C.M., Deshpande, A., Deshpande, A.J., Scott, D.A., Dawson, D.W., and Commisso, C. (2024). Cell polarity proteins promote macropinocytosis in response to metabolic stress. Nat Commun 15, 10541. 10.1038/s41467-024-54788-9.

24. Zhang, Y., and Commisso, C. (2019). Macropinocytosis in Cancer: A Complex Signaling Network. Trends Cancer 5, 332–334. 10.1016/j.trecan.2019.04.002.

25. Lee, S.W., Zhang, Y., Jung, M., Cruz, N., Alas, B., and Commisso, C. (2019). EGFR-Pak Signaling Selectively Regulates Glutamine Deprivation-Induced Macropinocytosis. Dev Cell 50, 381–392 e385. 10.1016/j.devcel.2019.05.043.

26. Katt, W.P., Lukey, M.J., and Cerione, R.A. (2017). A tale of two glutaminases: homologous enzymes with distinct roles in tumorigenesis. Future Med Chem 9, 223–243. 10.4155/fmc-2016-0190.

27. Cassago, A., Ferreira, A.P., Ferreira, I.M., Fornezari, C., Gomes, E.R., Greene, K.S., Pereira, H.M., Garratt, R.C., Dias, S.M., and Ambrosio, A.L. (2012). Mitochondrial localization and structure-based phosphate activation mechanism of Glutaminase C with implications for cancer metabolism. Proc Natl Acad Sci U S A 109, 1092–1097. 10.1073/pnas.1112495109.

28. Wang, J.B., Erickson, J.W., Fuji, R., Ramachandran, S., Gao, P., Dinavahi, R., Wilson, K.F., Ambrosio, A.L., Dias, S.M., Dang, C.V., and Cerione, R.A. (2010). Targeting mitochondrial glutaminase activity inhibits oncogenic transformation. Cancer Cell 18, 207–219. 10.1016/j.ccr.2010.08.009.

29. Xu, L., Yin, Y., Li, Y., Chen, X., Chang, Y., Zhang, H., Liu, J., Beasley, J., McCaw, P., Zhang, H., et al. (2021). A glutaminase isoform switch drives therapeutic resistance and disease progression of prostate cancer. Proc Natl Acad Sci U S A 118. 10.1073/pnas.2012748118.

30. Shalom, B., Farago, M., Pikarsky, E., and Katzav, S. (2018). Vav1 mutations identified in human cancers give rise to different oncogenic phenotypes. Oncogenesis 7, 80. 10.1038/s41389-018-0091-1.

31. Katzav, S., Martin-Zanca, D., and Barbacid, M. (1989). vav, a novel human oncogene derived from a locus ubiquitously expressed in hematopoietic cells. EMBO J 8, 2283–2290. 10.1002/j.1460-2075.1989.tb08354.x.

32. Fernandez-Zapico, M.E., Gonzalez-Paz, N.C., Weiss, E., Savoy, D.N., Molina, J.R., Fonseca, R., Smyrk, T.C., Chari, S.T., Urrutia, R., and Billadeau, D.D. (2005). Ectopic expression of VAV1 reveals an unexpected role in pancreatic cancer tumorigenesis. Cancer Cell 7, 39–49. 10.1016/j.ccr.2004.11.024.

33. Katzav, S. (2015). Vav1: A Dr. Jekyll and Mr. Hyde protein--good for the hematopoietic system, bad for cancer. Oncotarget 6, 28731–28742. 10.18632/oncotarget.5086.

34. Razidlo, G.L., Wang, Y., Chen, J., Krueger, E.W., Billadeau, D.D., and McNiven, M.A. (2013). Dynamin 2 potentiates invasive migration of pancreatic tumor cells through stabilization of the Rac1 GEF Vav1. Dev Cell 24, 573–585. 10.1016/j.devcel.2013.02.010.

35. Razidlo, G.L., Schroeder, B., Chen, J., Billadeau, D.D., and McNiven, M.A. (2014). Vav1 as a central regulator of invadopodia assembly. Curr Biol 24, 86–93. 10.1016/j.cub.2013.11.013.

36. Razidlo, G.L., Magnine, C., Sletten, A.C., Hurley, R.M., Almada, L.L., Fernandez-Zapico, M.E., Ji, B., and McNiven, M.A. (2015). Targeting Pancreatic Cancer Metastasis by Inhibition of Vav1, a Driver of Tumor Cell Invasion. Cancer Res 75, 2907–2915. 10.1158/0008-5472.CAN-14-3103.

37. Tader, B.R., Almada, L.L., Toruner, M., LaRue-Nolan, K.C., Marks, D.L., Sigafoos, A.N., Hilario-Garcia, L., Gainullin, V.G., Billadeau, D.D., and Fernandez-Zapico, M.E. (2026). Nuclear VAV1 increases GLI1-dependent transcription in pancreatic cancer cells. J Biol Chem 302, 110988. 10.1016/j.jbc.2025.110988.

38. Salaymeh, Y., Farago, M., Sebban, S., Shalom, B., Pikarsky, E., and Katzav, S. (2020). Vav1 and mutant K-Ras synergize in the early development of pancreatic ductal adenocarcinoma in mice. Life Sci Alliance 3. 10.26508/lsa.202000661.

39. Shalom, B., Salaymeh, Y., Risling, M., and Katzav, S. (2023). Unraveling the Oncogenic Potential of VAV1 in Human Cancer: Lessons from Mouse Models. Cells 12. 10.3390/cells12091276.

40. Commisso, C., Davidson, S.M., Soydaner-Azeloglu, R.G., Parker, S.J., Kamphorst, J.J., Hackett, S., Grabocka, E., Nofal, M., Drebin, J.A., Thompson, C.B., et al. (2013). Macropinocytosis of protein is an amino acid supply route in Ras-transformed cells. Nature 497, 633–637. 10.1038/nature12138.

41. Mylvaganam, S., Freeman, S.A., and Grinstein, S. (2021). The cytoskeleton in phagocytosis and macropinocytosis. Curr Biol 31, R619–R632. 10.1016/j.cub.2021.01.036.

42. Salloum, G., Bresnick, A.R., and Backer, J.M. (2023). Macropinocytosis: mechanisms and regulation. Biochem J 480, 335–362. 10.1042/BCJ20210584.

43. Turner, M., and Billadeau, D.D. (2002). VAV proteins as signal integrators for multi-subunit immune-recognition receptors. Nat Rev Immunol 2, 476–486. 10.1038/nri840.

44. Tybulewicz, V.L. (2005). Vav-family proteins in T-cell signalling. Curr Opin Immunol 17, 267–274. 10.1016/j.coi.2005.04.003.

45. Ghandi, M., Huang, F.W., Jane-Valbuena, J., Kryukov, G.V., Lo, C.C., McDonald, E.R., 3rd, Barretina, J., Gelfand, E.T., Bielski, C.M., Li, H., et al. (2019). Next-generation characterization of the Cancer Cell Line Encyclopedia. Nature 569, 503–508. 10.1038/s41586-019-1186-3.

46. Subramanian, A., Tamayo, P., Mootha, V.K., Mukherjee, S., Ebert, B.L., Gillette, M.A., Paulovich, A., Pomeroy, S.L., Golub, T.R., Lander, E.S., and Mesirov, J.P. (2005). Gene set enrichment analysis: a knowledge-based approach for interpreting genome-wide expression profiles. Proc Natl Acad Sci U S A 102, 15545–15550. 10.1073/pnas.0506580102.

47. Mootha, V.K., Lindgren, C.M., Eriksson, K.F., Subramanian, A., Sihag, S., Lehar, J., Puigserver, P., Carlsson, E., Ridderstrale, M., Laurila, E., et al. (2003). PGC-1alpha-responsive genes involved in oxidative phosphorylation are coordinately downregulated in human diabetes. Nat Genet 34, 267–273. 10.1038/ng1180.

48. Pang, Z., Lu, Y., Zhou, G., Hui, F., Xu, L., Viau, C., Spigelman, A.F., MacDonald, P.E., Wishart, D.S., Li, S., and Xia, J. (2024). MetaboAnalyst 6.0: towards a unified platform for metabolomics data processing, analysis and interpretation. Nucleic Acids Res 52, W398–W406. 10.1093/nar/gkae253.

49. Li, H., Ning, S., Ghandi, M., Kryukov, G.V., Gopal, S., Deik, A., Souza, A., Pierce, K., Keskula, P., Hernandez, D., et al. (2019). The landscape of cancer cell line metabolism. Nat Med 25, 850–860. 10.1038/s41591-019-0404-8.

50. Edwards, N.J., Oberti, M., Thangudu, R.R., Cai, S., McGarvey, P.B., Jacob, S., Madhavan, S., and Ketchum, K.A. (2015). The CPTAC Data Portal: A Resource for Cancer Proteomics Research. J Proteome Res 14, 2707–2713. 10.1021/pr501254j.

51. Cancer Genome Atlas Research, N., Weinstein, J.N., Collisson, E.A., Mills, G.B., Shaw, K.R., Ozenberger, B.A., Ellrott, K., Shmulevich, I., Sander, C., and Stuart, J.M. (2013). The Cancer Genome Atlas Pan-Cancer analysis project. Nat Genet 45, 1113–1120. 10.1038/ng.2764.

52. Badgley, M.A., Kremer, D.M., Maurer, H.C., DelGiorno, K.E., Lee, H.J., Purohit, V., Sagalovskiy, I.R., Ma, A., Kapilian, J., Firl, C.E.M., et al. (2020). Cysteine depletion induces pancreatic tumor ferroptosis in mice. Science 368, 85–89. 10.1126/science.aaw9872.

53. Xiao, Y., Wang, W., Wang, G., Liu, Y., and Gong, J. (2026). Navigating the complexities of ferroptosis in pancreatic ductal adenocarcinoma: roles, mechanisms and potential applications. Cell Death Discov 12. 10.1038/s41420-026-02987-2.

54. Armstrong, J.S., Steinauer, K.K., Hornung, B., Irish, J.M., Lecane, P., Birrell, G.W., Peehl, D.M., and Knox, S.J. (2002). Role of glutathione depletion and reactive oxygen species generation in apoptotic signaling in a human B lymphoma cell line. Cell Death Differ 9, 252–263. 10.1038/sj.cdd.4400959.

55. Ward, N.P., Yoon, S.J., Flynn, T., Sherwood, A.M., Olley, M.A., Madej, J., and DeNicola, G.M. (2024). Mitochondrial respiratory function is preserved under cysteine starvation via glutathione catabolism in NSCLC. Nat Commun 15, 4244. 10.1038/s41467-024-48695-2.

56. Suzuki, S., Tanaka, T., Poyurovsky, M.V., Nagano, H., Mayama, T., Ohkubo, S., Lokshin, M., Hosokawa, H., Nakayama, T., Suzuki, Y., et al. (2010). Phosphate-activated glutaminase (GLS2), a p53-inducible regulator of glutamine metabolism and reactive oxygen species. Proc Natl Acad Sci U S A 107, 7461–7466. 10.1073/pnas.1002459107.

57. Zhang, J., Pavlova, N.N., and Thompson, C.B. (2017). Cancer cell metabolism: the essential role of the nonessential amino acid, glutamine. EMBO J 36, 1302–1315. 10.15252/embj.201696151.

58. Yoon, S.J., Combs, J.A., Falzone, A., Prieto-Farigua, N., Caldwell, S., Ackerman, H.D., Flores, E.R., and DeNicola, G.M. (2023). Comprehensive Metabolic Tracing Reveals the Origin and Catabolism of Cysteine in Mammalian Tissues and Tumors. Cancer Res 83, 1426–1442. 10.1158/0008-5472.CAN-22-3000.

59. Mates, J.M., Campos-Sandoval, J.A., de Los Santos-Jimenez, J., and Marquez, J. (2020). Glutaminases regulate glutathione and oxidative stress in cancer. Arch Toxicol 94, 2603–2623. 10.1007/s00204-020-02838-8.

60. Recouvreux, M.V., and Commisso, C. (2017). Macropinocytosis: A Metabolic Adaptation to Nutrient Stress in Cancer. Front Endocrinol (Lausanne) 8, 261. 10.3389/fendo.2017.00261.

61. Lambies, G., and Commisso, C. (2022). Macropinocytosis and Cancer: From Tumor Stress to Signaling Pathways. Subcell Biochem 98, 15–40. 10.1007/978-3-030-94004-1_2.

62. Shapiro, R.A., Farrell, L., Srinivasan, M., and Curthoys, N.P. (1991). Isolation, characterization, and in vitro expression of a cDNA that encodes the kidney isoenzyme of the mitochondrial glutaminase. J Biol Chem 266, 18792–18796.

63. Recouvreux, M.V., Grenier, S.F., Zhang, Y., Esparza, E., Lambies, G., Galapate, C.M., Maganti, S., Duong-Polk, K., Bhullar, D., Naeem, R., et al. (2024). Glutamine mimicry suppresses tumor progression through asparagine metabolism in pancreatic ductal adenocarcinoma. Nat Cancer 5, 100–113. 10.1038/s43018-023-00649-1.

64. Rais, R., Lemberg, K.M., Tenora, L., Arwood, M.L., Pal, A., Alt, J., Wu, Y., Lam, J., Aguilar, J.M.H., Zhao, L., et al. (2022). Discovery of DRP-104, a tumor-targeted metabolic inhibitor prodrug. Sci Adv 8, eabq5925. 10.1126/sciadv.abq5925.

65. Billadeau, D.D., Mackie, S.M., Schoon, R.A., and Leibson, P.J. (2000). Specific subdomains of Vav differentially affect T cell and NK cell activation. J Immunol 164, 3971–3981. 10.4049/jimmunol.164.8.3971.

66. Yu, B., Martins, I.R., Li, P., Amarasinghe, G.K., Umetani, J., Fernandez-Zapico, M.E., Billadeau, D.D., Machius, M., Tomchick, D.R., and Rosen, M.K. (2010). Structural and energetic mechanisms of cooperative autoinhibition and activation of Vav1. Cell 140, 246–256. 10.1016/j.cell.2009.12.033.

67. West, M.A., Prescott, A.R., Eskelinen, E.L., Ridley, A.J., and Watts, C. (2000). Rac is required for constitutive macropinocytosis by dendritic cells but does not control its downregulation. Curr Biol 10, 839–848. 10.1016/s0960-9822(00)00595-9.

68. Lawson, C.D., and Ridley, A.J. (2018). Rho GTPase signaling complexes in cell migration and invasion. J Cell Biol 217, 447–457. 10.1083/jcb.201612069.

69. Garcia-Bermudez, J., Badgley, M.A., Prasad, S., Baudrier, L., Liu, Y., La, K., Soula, M., Williams, R.T., Yamaguchi, N., Hwang, R.F., et al. (2022). Adaptive stimulation of macropinocytosis overcomes aspartate limitation in cancer cells under hypoxia. Nat Metab 4, 724–738. 10.1038/s42255-022-00583-z.

70. Burton, K.M., Johnson, K.M., Krueger, E.W., Razidlo, G.L., and McNiven, M.A. (2021). Distinct forms of the actin cross-linking protein alpha-actinin support macropinosome internalization and trafficking. Mol Biol Cell 32, 1393–1407. 10.1091/mbc.E20-12-0755.

71. Jayashankar, V., and Edinger, A.L. (2020). Macropinocytosis confers resistance to therapies targeting cancer anabolism. Nat Commun 11, 1121. 10.1038/s41467-020-14928-3.

72. Yoo, H.C., Yu, Y.C., Sung, Y., and Han, J.M. (2020). Glutamine reliance in cell metabolism. Exp Mol Med 52, 1496–1516. 10.1038/s12276-020-00504-8.

73. Li, K., and Underhill, D.M. (2026). Phagocytosis: a process that shapes immune responses to engulfed meals. Nat Rev Immunol 26, 255–268. 10.1038/s41577-025-01231-9.

74. Wang, P., Geng, J., Gao, J., Zhao, H., Li, J., Shi, Y., Yang, B., Xiao, C., Linghu, Y., Sun, X., et al. (2019). Macrophage achieves self-protection against oxidative stress-induced ageing through the Mst-Nrf2 axis. Nat Commun 10, 755. 10.1038/s41467-019-08680-6.

75. Su, H., Yang, F., Fu, R., Li, X., French, R., Mose, E., Pu, X., Trinh, B., Kumar, A., Liu, J., et al. (2021). Cancer cells escape autophagy inhibition via NRF2-induced macropinocytosis. Cancer Cell 39, 678–693 e611. 10.1016/j.ccell.2021.02.016.

76. Guo, C.J., Wang, Z.X., and Liu, J.L. (2024). Structural basis for activation and filamentation of glutaminase. Cell Res 34, 76–79. 10.1038/s41422-023-00886-0.

77. Li, Y., Peer, J., Zhao, R., Xu, Y., Wu, B., Wang, Y., Tian, C., Huang, Y., and Zheng, J. (2017). Serial deletion reveals structural basis and stability for the core enzyme activity of human glutaminase 1 isoforms: relevance to excitotoxic neurodegeneration. Transl Neurodegener 6, 10. 10.1186/s40035-017-0080-x.

78. Feng, S., Aplin, C., Nguyen, T.T., Milano, S.K., and Cerione, R.A. (2024). Filament formation drives catalysis by glutaminase enzymes important in cancer progression. Nat Commun 15, 1971. 10.1038/s41467-024-46351-3.

79. Han, T., Zhan, W., Gan, M., Liu, F., Yu, B., Chin, Y.E., and Wang, J.B. (2018). Phosphorylation of glutaminase by PKCepsilon is essential for its enzymatic activity and critically contributes to tumorigenesis. Cell Res 28, 655–669. 10.1038/s41422-018-0021-y.

80. Daemen, A., Liu, B., Song, K., Kwong, M., Gao, M., Hong, R., Nannini, M., Peterson, D., Liederer, B.M., de la Cruz, C., et al. (2018). Pan-Cancer Metabolic Signature Predicts Co-Dependency on Glutaminase and De Novo Glutathione Synthesis Linked to a High-Mesenchymal Cell State. Cell Metab 28, 383–399 e389. 10.1016/j.cmet.2018.06.003.

81. Milano, S.K., Huang, Q., Nguyen, T.T., Ramachandran, S., Finke, A., Kriksunov, I., Schuller, D.J., Szebenyi, D.M., Arenholz, E., McDermott, L.A., et al. (2022). New insights into the molecular mechanisms of glutaminase C inhibitors in cancer cells using serial room temperature crystallography. J Biol Chem 298, 101535. 10.1016/j.jbc.2021.101535.

82. Campos-Sandoval, J.A., Martin-Rufian, M., Cardona, C., Lobo, C., Penalver, A., and Marquez, J. (2015). Glutaminases in brain: Multiple isoforms for many purposes. Neurochem Int 88, 1–5. 10.1016/j.neuint.2015.03.006.

83. Pasquali, C.C., Islam, Z., Adamoski, D., Ferreira, I.M., Righeto, R.D., Bettini, J., Portugal, R.V., Yue, W.W., Gonzalez, A., Dias, S.M.G., and Ambrosio, A.L.B. (2017). The origin and evolution of human glutaminases and their atypical C-terminal ankyrin repeats. J Biol Chem 292, 11572–11585. 10.1074/jbc.M117.787291.

84. Shankar, S., Ramachandran, S., Tulsian, N., Radhakrishnan, S., Jobichen, C., and Sivaraman, J. (2023). A novel allosteric site employs a conserved inhibition mechanism in human kidney-type glutaminase. FEBS J 290, 2437–2448. 10.1111/febs.16658.

85. Mosavi, L.K., Cammett, T.J., Desrosiers, D.C., and Peng, Z.Y. (2004). The ankyrin repeat as molecular architecture for protein recognition. Protein Sci 13, 1435–1448. 10.1110/ps.03554604.

86. Yadav, U.C., and Ramana, K.V. (2013). Regulation of NF-kappaB-induced inflammatory signaling by lipid peroxidation-derived aldehydes. Oxid Med Cell Longev 2013, 690545. 10.1155/2013/690545.

87. Faubert, B., Solmonson, A., and DeBerardinis, R.J. (2020). Metabolic reprogramming and cancer progression. Science 368. 10.1126/science.aaw5473.

88. Bergers, G., and Fendt, S.M. (2021). The metabolism of cancer cells during metastasis. Nat Rev Cancer 21, 162–180. 10.1038/s41568-020-00320-2.

89. Wei, Q., Qian, Y., Yu, J., and Wong, C.C. (2020). Metabolic rewiring in the promotion of cancer metastasis: mechanisms and therapeutic implications. Oncogene 39, 6139–6156. 10.1038/s41388-020-01432-7.

90. Nooren, R.E., Johnson, K.M., Marley, M.G., Rozeveld, C.N., Gibbard, D.F., Correa, Z.K.O., Gedik, M.E., Espe, T., Hitosugi, T., Lanza, I.R., et al. (2026). Lysosomal lipid metabolism promotes tumor cell invasion through local energetics and membrane lipid remodeling. bioRxiv. 10.64898/2026.06.05.729624.

91. Lv, H., Han, X., Yang, Y., Shen, J., Yin, Y., and Liu, Y. (2025). Glutamine: a new strategy for targeted metabolic therapy in the tumor microenvironment. Cell Death Discov 11, 459. 10.1038/s41420-025-02767-4.

92. Torrino, S., Grasset, E.M., Audebert, S., Belhadj, I., Lacoux, C., Haynes, M., Pisano, S., Abelanet, S., Brau, F., Chan, S.Y., et al. (2021). Mechano-induced cell metabolism promotes microtubule glutamylation to force metastasis. Cell Metab 33, 1342–1357 e1310. 10.1016/j.cmet.2021.05.009.

93. Boj, S.F., Hwang, C.I., Baker, L.A., Engle, D.D., Tuveson, D.A., and Clevers, H. (2016). Model organoids provide new research opportunities for ductal pancreatic cancer. Mol Cell Oncol 3, e1014757. 10.1080/23723556.2015.1014757.

94. Garcia-Bernal, D., Wright, N., Sotillo-Mallo, E., Nombela-Arrieta, C., Stein, J.V., Bustelo, X.R., and Teixido, J. (2005). Vav1 and Rac control chemokine-promoted T lymphocyte adhesion mediated by the integrin alpha4beta1. Mol Biol Cell 16, 3223–3235. 10.1091/mbc.e04-12-1049.

95. Wang, X., Shi, Z., Lu, H.Y., Kim, J.J., Bu, W., Villalobos, J.A., Perera, D.N., Jung, S.Y., Wang, T., Grimm, S.L., et al. (2022). High-throughput profiling of histone post-translational modifications and chromatin modifying proteins by reverse phase protein array. J Proteomics 262, 104596. 10.1016/j.jprot.2022.104596.

96. Chang, C.H., Zhang, M., Rajapakshe, K., Coarfa, C., Edwards, D., Huang, S., and Rosen, J.M. (2015). Mammary Stem Cells and Tumor-Initiating Cells Are More Resistant to Apoptosis and Exhibit Increased DNA Repair Activity in Response to DNA Damage. Stem Cell Reports 5, 378–391. 10.1016/j.stemcr.2015.07.009.

97. Coarfa, C., Grimm, S.L., Rajapakshe, K., Perera, D., Lu, H.Y., Wang, X., Christensen, K.R., Mo, Q., Edwards, D.P., and Huang, S. (2021). Reverse-Phase Protein Array: Technology, Application, Data Processing, and Integration. J Biomol Tech 32, 15–29. 10.7171/jbt.21-3202-001.

98. Kurmi, K., Hitosugi, S., Wiese, E.K., Boakye-Agyeman, F., Gonsalves, W.I., Lou, Z., Karnitz, L.M., Goetz, M.P., and Hitosugi, T. (2018). Carnitine Palmitoyltransferase 1A Has a Lysine Succinyltransferase Activity. Cell Rep 22, 1365–1373. 10.1016/j.celrep.2018.01.030.

99. Hwang, J.S., Kang, J., Kim, J., Eun, K., West, S., Bacho, H.E., Avalos, V., Shuff, S., Shin, D.M., Saba, N.F., et al. (2025). Non-canonical dihydrolipoyl transacetylase promotes chemotherapy resistance via mitochondrial tetrahydrofolate signaling. Nat Commun 16, 8932. 10.1038/s41467-025-63892-3.

100. Arafeh, R., Shibue, T., Dempster, J.M., Hahn, W.C., and Vazquez, F. (2025). The present and future of the Cancer Dependency Map. Nat Rev Cancer 25, 59–73. 10.1038/s41568-024-00763-x.

101. Gao, J., Aksoy, B.A., Dogrusoz, U., Dresdner, G., Gross, B., Sumer, S.O., Sun, Y., Jacobsen, A., Sinha, R., Larsson, E., et al. (2013). Integrative analysis of complex cancer genomics and clinical profiles using the cBioPortal. Sci Signal 6, pl1. 10.1126/scisignal.2004088.

102. Cerami, E., Gao, J., Dogrusoz, U., Gross, B.E., Sumer, S.O., Aksoy, B.A., Jacobsen, A., Byrne, C.J., Heuer, M.L., Larsson, E., et al. (2012). The cBio cancer genomics portal: an open platform for exploring multidimensional cancer genomics data. Cancer Discov 2, 401–404. 10.1158/2159-8290.CD-12-0095.

