## Supplemental Figures for "Glutaminase localization is coupled to redox balance, nutrient scavenging, and tumor cell invasion through the proto-oncogene VAV1"

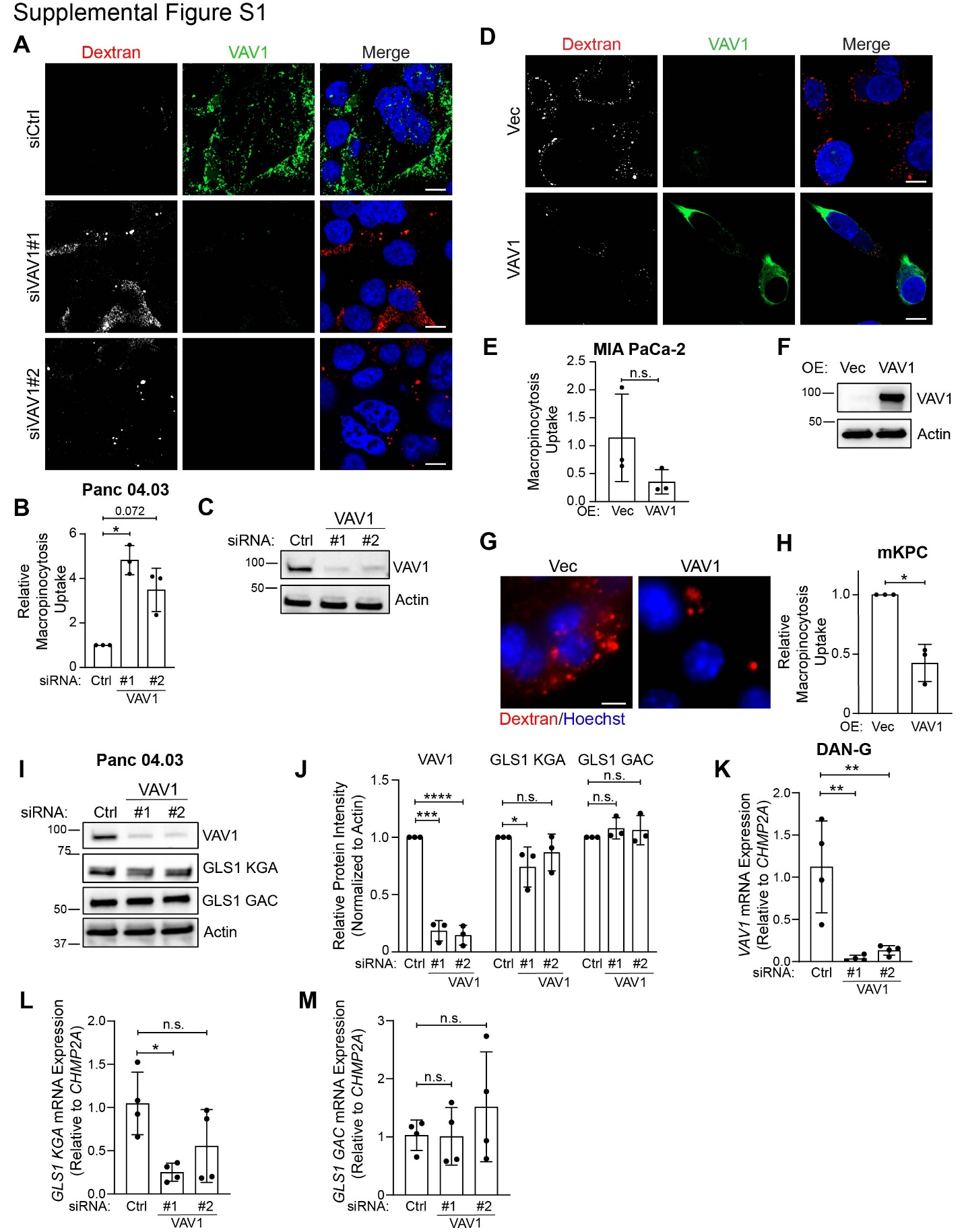

**Supplemental Figure S1.** **VAV1 regulates macropinocytosis-mediated nutrient uptake in multiple PDAC cells. A-C)** VAV1 knockdown (Panc 04.03 cells) significantly increases tetramethylrhodamine conjugated dextran (TMR-dextran) uptake (A-B). Western blot validation of VAV1 knockdown (C). **D-F)** VAV1 overexpression (MIA PaCa-2 cells) decreases TMR-dextran uptake (D-E). Western blot validation of VAV1 overexpression (F). **G-H)** Representative IF images showing stable VAV1 overexpression significantly decreases TMR-dextran uptake in mKPC cells, which lack endogenous VAV1 (G). Quantification of relative macropinocytic uptake via TMR-dextran particle number (H). **I-J)** Western blot showing the effect of VAV1 knockdown on GLS1 KGA and GLS1 GAC (I) and quantification of VAV1, GLS1 KGA and GLS1 GAC relative protein intensities (J). **K-M)** RT-qPCR showing VAV1 knockdown decreases the transcript level of GLS KGA but not GLS1 GAC in DAN-G cells. Scale bars, 10 µm. Bar graphs represent the mean ± SD for at least three independent biological replicates, with individual experiments shown as data points. p values were calculated using a paired Student’s t test (E, H) or repeated measure one-way ANOVA with post-hoc Dunnet’s test. *p < 0.05, **p < 0.01, ***p < 0.001 ****p < 0.0001, n.s. = not statistically significant.

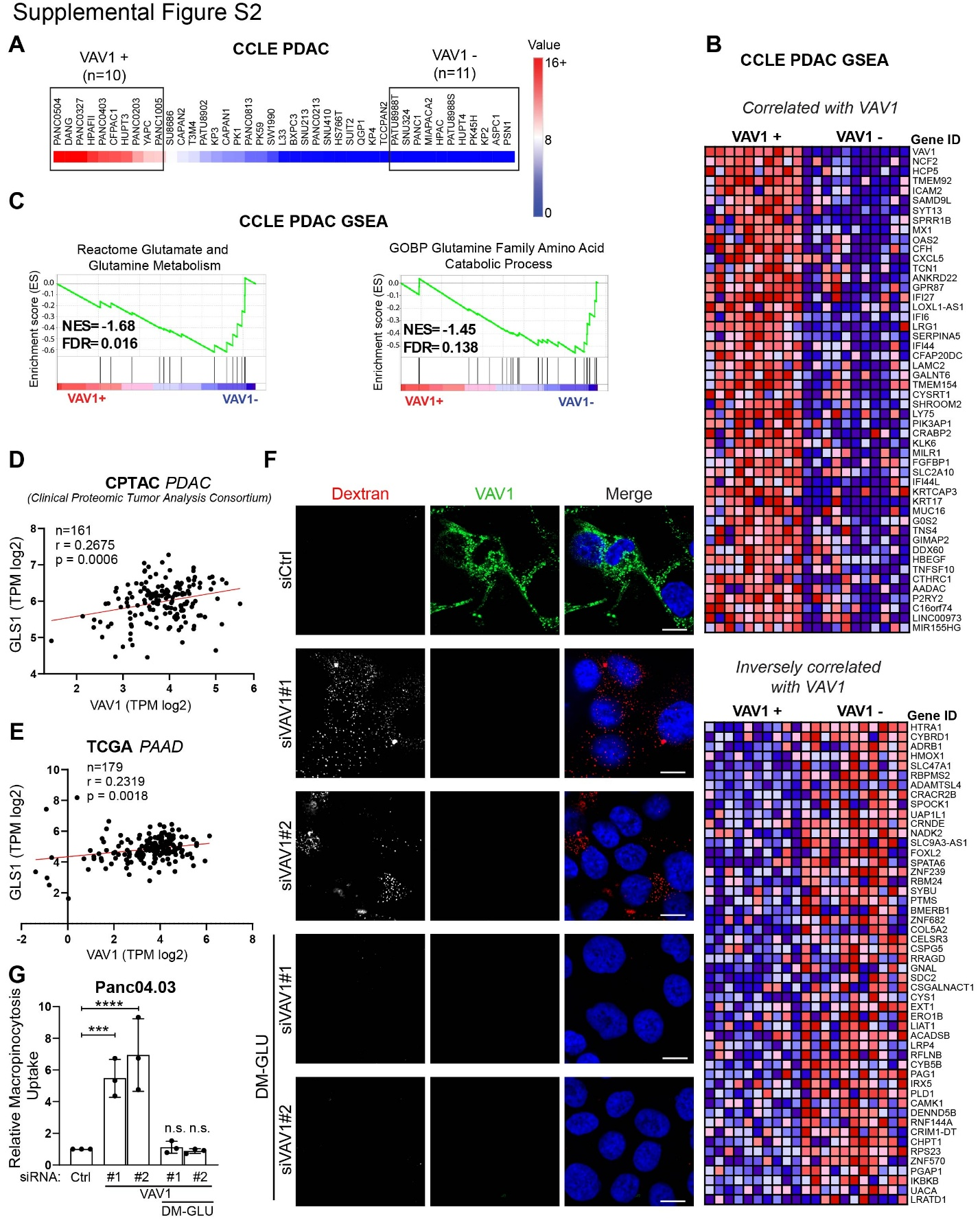

**Supplemental Figure S2.** **VAV1 regulates macropinocytosis-mediated nutrient uptake in PDAC cells by modulating glutamine metabolism A)** Heatmap showing relative VAV1 expression levels in CCLE PDAC cells. Upper quartile is determined as VAV1+ (n=10) and lower quartile is determined as VAV1-negative (n=11) from 42 PDAC cell lines. **B)** Heatmap of the top 50 differentially expressed genes for each phenotype. Expression values for the top 50 genes most highly correlated (upregulated or downregulated) with VAV1. Expression levels are depicted of red (high expression) and blue (low expression) ordered by their rank metric score. **C)** Gene set enrichment analysis (GSEA) was performed on Reactome glutamate and glutamine metabolism (NOM p-val= 0.0019) and GOBP glutamine family amino acid catabolic process (NOM p-val= 0.028) gene sets using RNA-seq data of VAV1+ and VAV1- cells from the CCLE PDAC cells. The green curve represents the running Enrichment Score (ES) across the ranked gene list. **D-E)** Spearman’s correlation between VAV1 and GLS1 mRNA expression levels in CPTAC (D) and TCGA (E) patient cohorts. Black dots represent each patient’s data and the red line represents the linear regression line. **F-G)** Amplified macropinocytosis induced by VAV1 knockdown (Panc 04.03 cells) is rescued by cell permeabilized Dimethyl L-glutamate (DM-GLU). Representative IF images of TMR Dextran (white) and VAV1 (green) (F) and quantification of the mean number of dextran puncta (G). Scale bars, 10 µm. Bar graphs represent the mean ± SD for at least three independent biological replicates, with individual experiments shown as data points. p values were calculated using a repeated measure one-way ANOVA with post-hoc Dunnet’s test. ***p < 0.001 ****p < 0.0001. n.s. = not statistically significant.

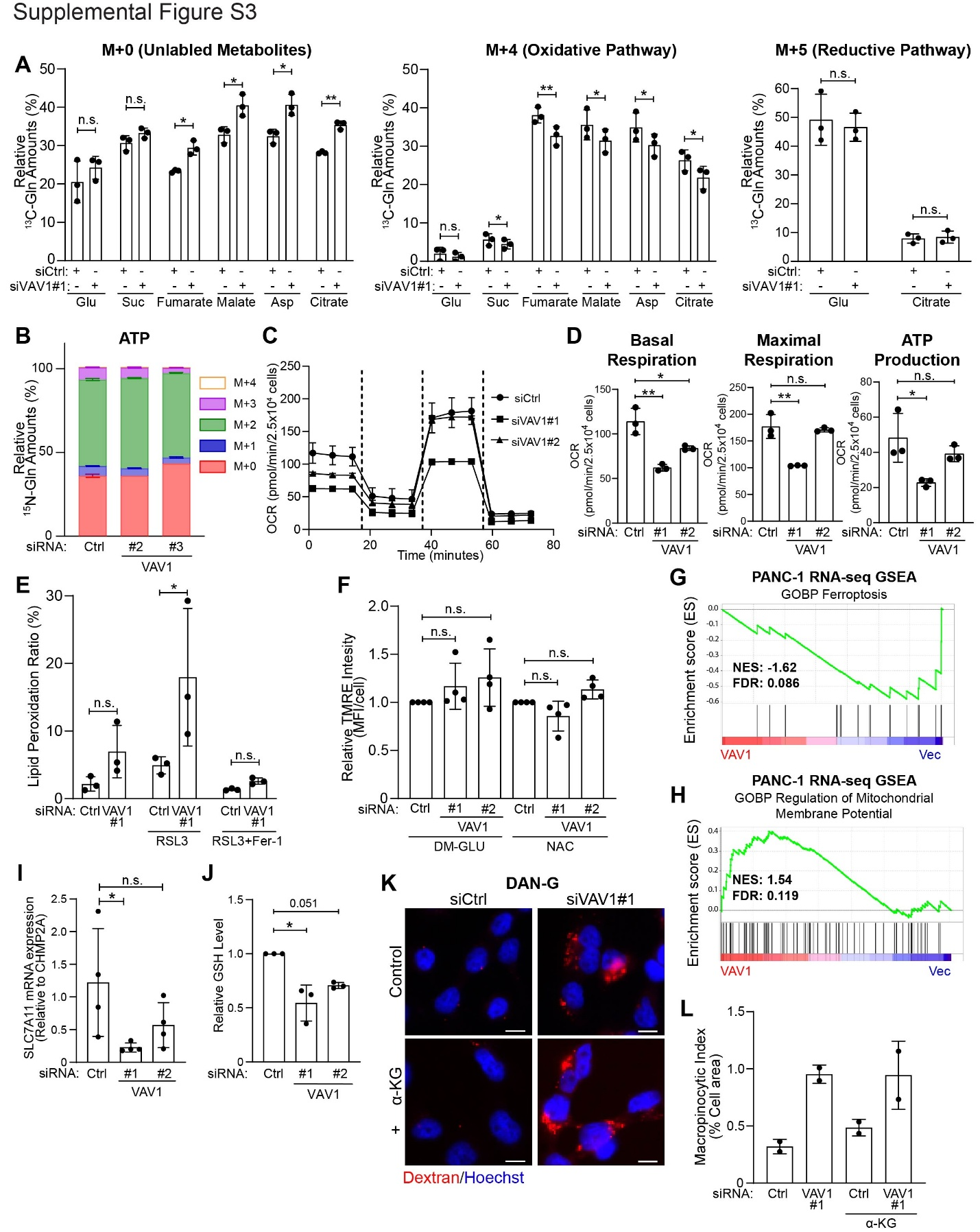

**Supplemental Figure S3.** **VAV1 knockdown decreases Gln-derived TCA cycle metabolites and increases mitochondrial stress and lipid peroxidation. A)** Metabolic tracing of ^13^C Gln-derived TCA cycle metabolites in DAN-G cells with VAV1 knockdown versus siRNA control. M+0 (unlabeled metabolites), (M+4 (oxidative pathway), M+5 (reductive pathway) states. The same data are presented in Figure 3B as stacked graphs but here are split out by metabolite. **B)** Metabolic tracing of ^15^N Gln into ATP following VAV1 knockdown in DAN-G cells. **C-D)** Seahorse mitochondrial stress test shows that Vav1 knockdown significantly lowers basal respiration rates. **E)** Phospholipid peroxidation measurements using BODIPY C11 following VAV1 knockdown in DAN-G cells. RSL3 was used as a positive and Ferrostatin (Fer) was used as a negative control. The ratios of oxidized to reduced lipids are shown. **F)** The reduced mitochondrial TMRE membrane potential in VAV1-knockdown DAN-G cells is rescued by either cell permeable dimethyl glutamate (DM-GLU) or the anti-oxidant N-acetyl cysteine (NAC). Samples were normalized to Control siRNA for each treatment. **G-H)** Gene set enrichment analysis (GSEA) was performed on GOBP Ferroptosis (G), and GOBP Regulation of Mitochondrial Membrane Potential (H) gene sets using RNA-seq data of PANC-1 cells overexpressing VAV1 versus vector control. The green curve represents the running Enrichment Score (ES) across the ranked gene list. **I)** RT-qPCR showing transcript levels of SLC7A11 following VAV1 knockdown in DAN-G cells. **J)** Relative glutathione (GSH) level was decreased by VAV1 knockdown in DAN-G cells. **K-L)** Cell permeable dimethyl α-KG does not reverse the increased macropinocytosis uptake (TMR dextran, red) induced by Vav1 knockdown in DAN-G cells. The mean area of TMR dextran was measured per cell. Scale bars, 10 µm. Bar graphs represent the mean ± SD for at least three independent biological replicates, with individual experiments shown as data points. p values were calculated using a paired Student’s t test (A) or a repeated measure one-way ANOVA with post-hoc Dunnet’s test (D-E, J-K) or repeated measure two-way ANOVA followed by a Sidak’s multiple comparison test (F). *p < 0.05, **p < 0.01, n.s. = not statistically significant.

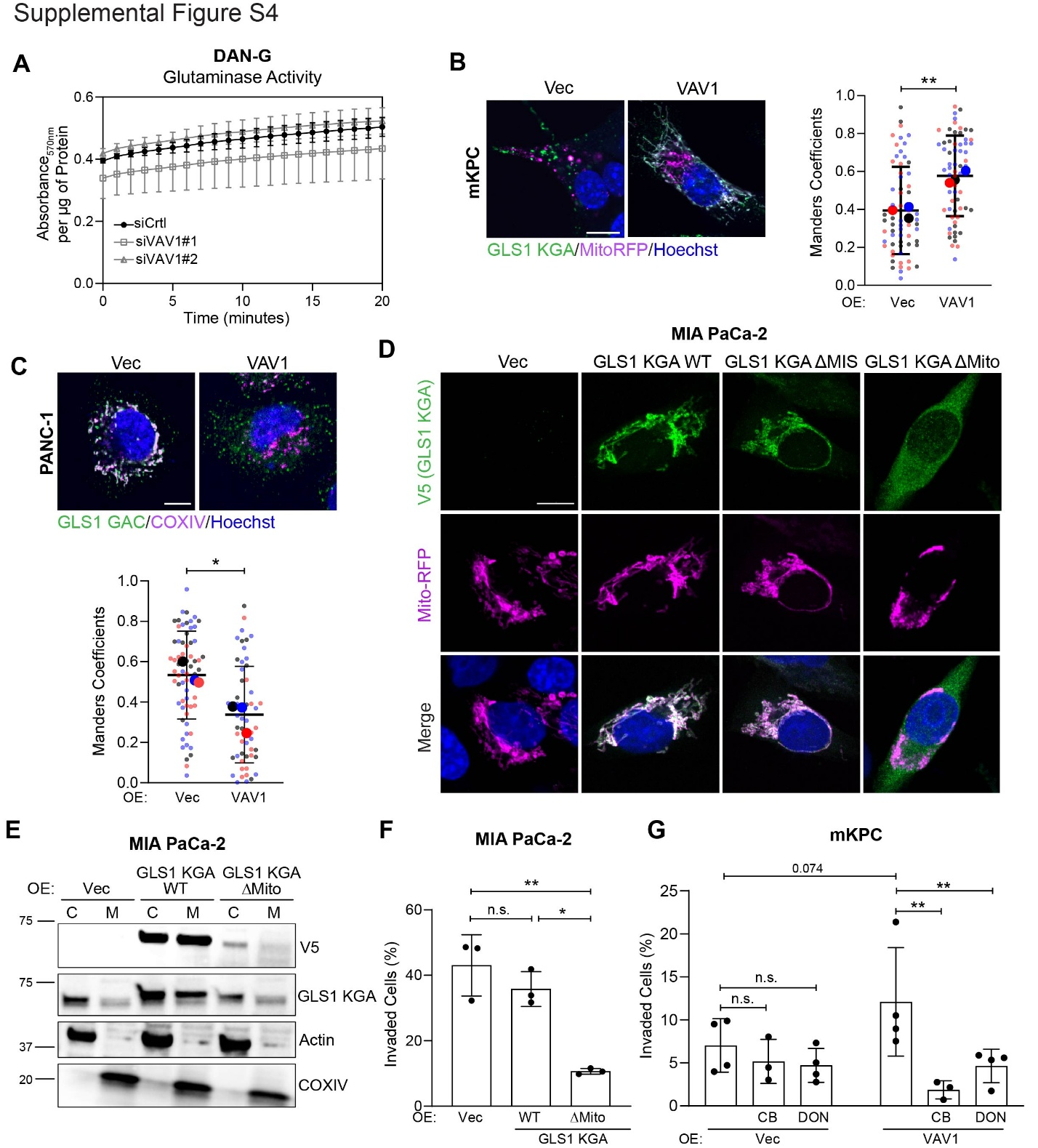

**Supplemental Figure S4.** **GLS1 KGA mitochondrial localization is regulated by VAV1 and promotes cancer cell invasion. A)** Glutaminase activity assay following VAV1 knockdown in DAN-G cells. A two-way ANOVA was performed to statistically assess the time-dependent enzymatic changes between the two conditions. **B)** Stable overexpression of VAV1 significantly increased localization of GLS1 KGA (green) to mitochondria (MitoRFP, magenta) in mKPC cells. **C)** Overexpression of VAV1 does not increase localization GLS1 GAC (green) to mitochondria (COXIV, magenta). For graphed data points in B and C, each color represents an independent biological replicate. Small points indicate individual cells, and larger points are the means of individual biological replicates. **D)** Immunofluorescence images showing mislocalization of GLS1 KGA (green) following deletion of the N terminus. Mitochondria are marked by Mito-RFP (magenta). **E)** Subcellular fractionation of MIA PaCa-2 cells after transfection with the GLS1 KGA WT or ΔMito followed by western blot. Actin: cytosolic fraction, COXIV: mitochondrial fraction. **F)** Overexpression of GLS1 KGA ΔMito significantly decreased transwell invasion by MIA PaCa-2 cells. **G)** Transwell invasion assays demonstrating stable VAV1 overexpression makes mKPC cells more sensitive to the anti-invasive effects of the GLS1 inhibitor CB-839 and the glutamine mimetic and antagonist 6-diazo-5-oxo-L-norleucine (DON). Scale bars, 10 µm. Bar graphs represent the mean ± SD for at least three independent biological replicates, with individual experiments shown as data points. p values were calculated using a paired Student’s t test (B, C), a repeated measure one-way ANOVA with post-hoc Dunnet’s test (F), or repeated measure two-way ANOVA followed by a Sidak’s multiple comparison test (A, G). *p < 0.05, **p < 0.01, n.s. = not statistically significant.

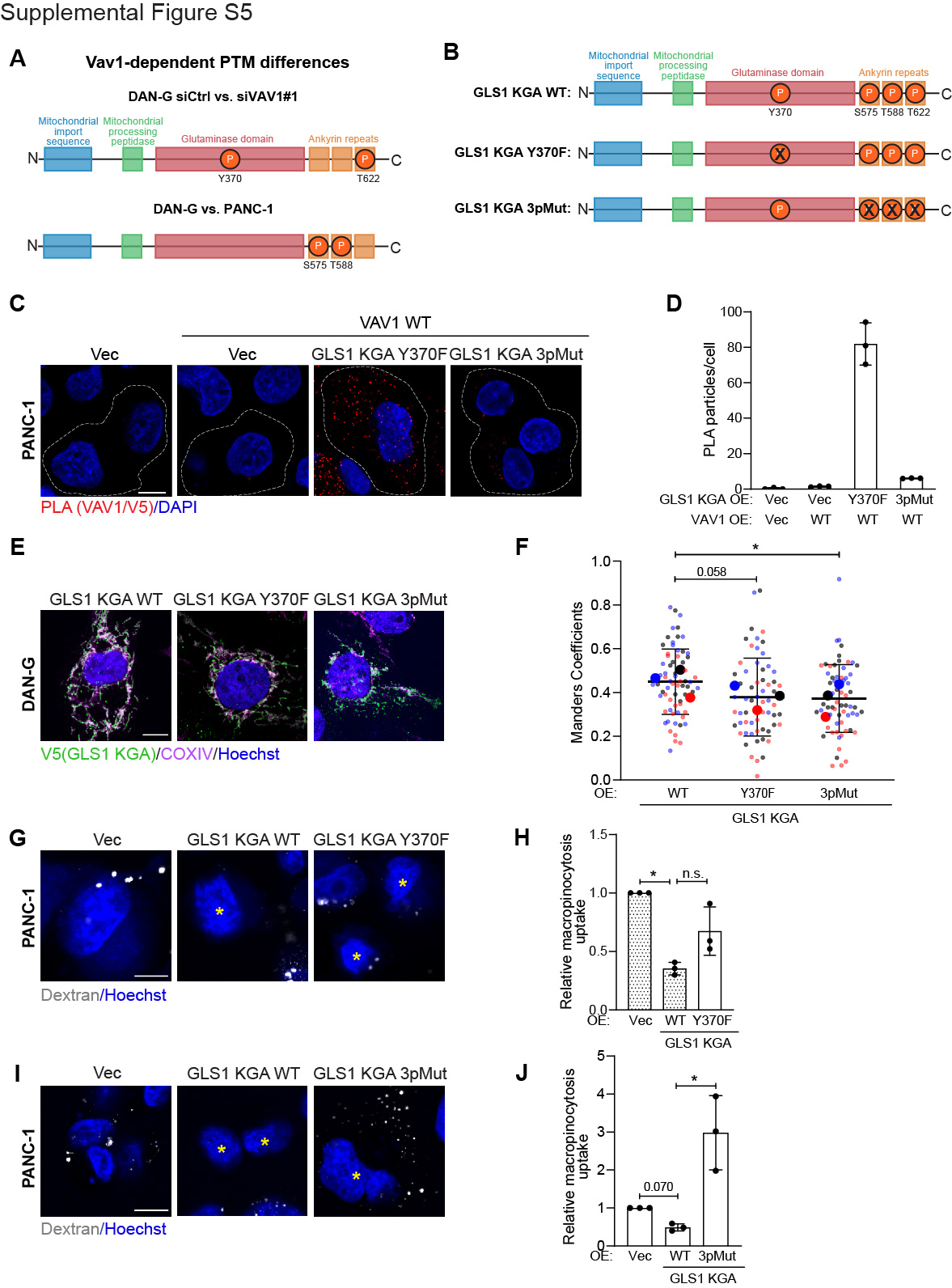

**Supplemental Figure 5.** **Phosphorylation of the ankyrin repeat domain of GLS1 KGA controls its mitochondrial localization and modulates macropinocytosis. A)** Schematic of phosphorylation sites on GLS1 KGA identified by LC-MS either following VAV1 knockdown in DAN-G cells (Vav1+), or in DAN-G cells versus PANC-1 (VAV1-negative). **B)** Schematic showing domains of GLS1 KGA with disruptive mutations of putative phosphorylation sites. **C-D)** Proximity ligation assay (PLA, red) showing association between WT VAV1 and phospho-mutated forms of GLS1 KGA co-transfected into PANC-1 cells. Transfected cells are outlined (C). The mean number of PLA particles per cell was quantified (D). **E-F)** Colocalization of GLS1 KGA WT or mutants (V5 epitope tag, green) with mitochondria (COXIV, magenta) in DAN-G cells For graphed data points, each color represents an independent biological replicate. Small points indicate individual cells, and larger points are the means of individual biological replicates. **G-J)** TMR-dextran (white) indicating macropinocytosis in DAN-G cells expressing the indicated phosphorylation mutants of GLS1 KGA. Yellow stars indicate transfected cells. The mean number of TMR Dextran puncta was scored per cell. Shaded bars in (H) represent the same control and WT conditions shown in Fig 5I since the mutants were run in the same experiments, but are split out for clarity of presentation. Scale bar, 10 µm. Bar graphs represent the mean ± SD for at least three independent biological replicates, with individual experiments shown as data points. p values were calculated using a repeated measure one-way ANOVA with post-hoc Dunnet’s test. *p < 0.05, n.s. = not statistically significant.

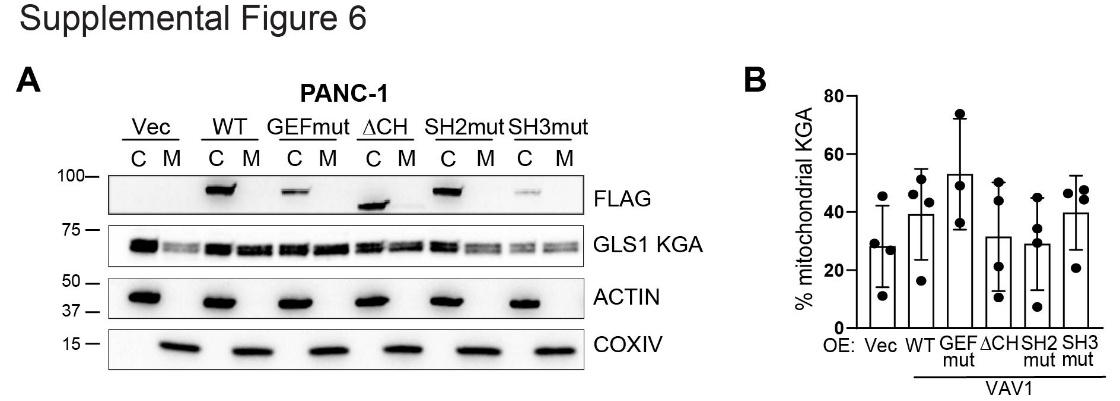

**Supplemental Figure 6.** **VAV1 regulates GLS1 KGA mitochondrial localization in a GEF-independent manner. A)** Mitochondrial fractionation followed by western blot of PANC-1 cells transfected with the indicated VAV1 mutants. M: Mitochondrial fraction; C: Cytosolic fraction. Actin is a loading control for the cytosolic fraction and COXIV is a loading control for the mitochondrial fraction. **B)** Mitochondrial GLS1 KGA protein intensity was quantified and normalized to cytoplasmic + mitochondrial GLS1 KGA. Transfected and untransfected cells are pooled together, and variability in expression levels following transient transfections leads to variability in absolute mitochondrial localization of endogenous GLS1 KGA.
